# Structural basis for recruitment of ATG16L1 by the V-ATPase after proton gradient disruption

**DOI:** 10.64898/2026.12.11.771775

**Authors:** James D Le Cornu, Rebecca J Marrow, Carmen Figueras Novoa, Lewis J Timimi, Patricia Diaz Belamendia, Beatriz Montaner, Millie Smith, Andrea Nans, Rozbeh Baradaran, Yew Mun Yip, Christelle Soudy, Rachel Ulferts, Charlotte Odendall, Antoni G Wrobel, John L Rubinstein, Rupert Beale

## Abstract

In response to disrupted proton gradients, proton-pumping V-ATPases recruit the autophagy protein ATG16L1. This process results in ATG8 recruitment to perturbed intracellular compartments within minutes after sterile damage or during infection. Conjugation of ATG8s to single membranes (CASM) promotes V-ATPase assembly, induces lysosome biogenesis and coordinates membrane repair. The structural basis for ATG16L1 recruitment in this crucial damage response is unknown. We combine cryo-electron microscopy, cross-linking mass spectrometry, and molecular dynamics to determine the V-ATPase/ATG16L1 structure, revealing mutations that inhibit lysosomal biogenesis. Additionally, mEAK-7, a V-ATPase associated factor, was observed at an increased amount in CASM-induced V-ATPases. As mEAK-7 dissociates from the V-ATPase upon ATP hydrolysis this indicates an increase in assembled but non-rotating holocomplexes. We propose that stalling of the V-ATPase in response to disrupted pH acts as the signal for ATG16L1 recruitment.

## Introduction

Compartmentalisation is fundamental to eukaryotic life. Membrane-enclosed structures enable the generation of electrochemical gradients that allow specialized organelles to function. Within the endo-lysosomal and secretory compartments, acidic pH is maintained by the action of proton-pumping vacuolar-type ATPases (V-ATPases). If these proton gradients are disrupted, the V-ATPases directly recruit components of the autophagy machinery to non-autophagosomal membranes, acting as a first responder to damage ^1^. This is an evolutionarily ancient phenomenon present in plants and animals ^2,3^. As ubiquitin-like Autophagy-related protein 8 (ATG8) molecules are directly conjugated to endolysosomal or secretory pathway membranes, rather than double-membrane autophagosomes, this process is known as Conjugation of ATG8s to Single Membranes (CASM). To achieve this, V-ATPases that cannot maintain acidic pH gradients recruit the E3-ubiquitin ligase like complex ATG5–ATG12/ATG16L1 to membranes ^1,4^. This recruitment conjugates the ATG8 proteins (microtubule-associated proteins 1A/1B light chain 3 (LC3s) and gamma-aminobutyric acid receptor-associated proteins (GABARAPs)) to membrane phosphatidylserine and phosphatidylethanolamine ^5^. ATG8s then recruit the mammalian regulator of ATPase of vacuoles and endosomes (RAVE) complex, which assembles more V-ATPases to restore appropriately acidic pH ^6,7^ and drives transcription of V-ATPase genes via transcription factor E3 (TFE3) and transcription factor EB (TFEB) ^8–10^. CASM also coordinates recruitment of membrane repair machinery including endosomal sorting complexes required for transport (ESCRT) ^11–13^ and lipid-transfer proteins ^14–16^. CASM plays a crucial role in host defense, and is targeted by viruses and bacteria ^17–21^ as well as being triggered by the innate-immune sensor Stimulator of Interferon Genes (STING) ^1,22–24^. Aberrant activation of CASM contributes to the development of Follicular Lymphoma via constitutive TFEB activation ^10^.

The crucial step in CASM is recruitment of the ATG5–ATG12/ATG16L1 complex to the V-ATPase (Fig. 1A). The molecular basis for this mechanism is unknown, though we previously demonstrated that the C-terminal WD40 domain of ATG16L1 ^25^ and the V_1_H subunit of the V-ATPase are required ^1^. Determining the structural basis for this involvement has been elusive because of the difficulty of working with the V-ATPase holocomplex, the abundance of disordered regions in full-length ATG16L1, and the low affinity of the interaction between V_1_H and ATG16L1 ^1^.

**Fig. 1.**
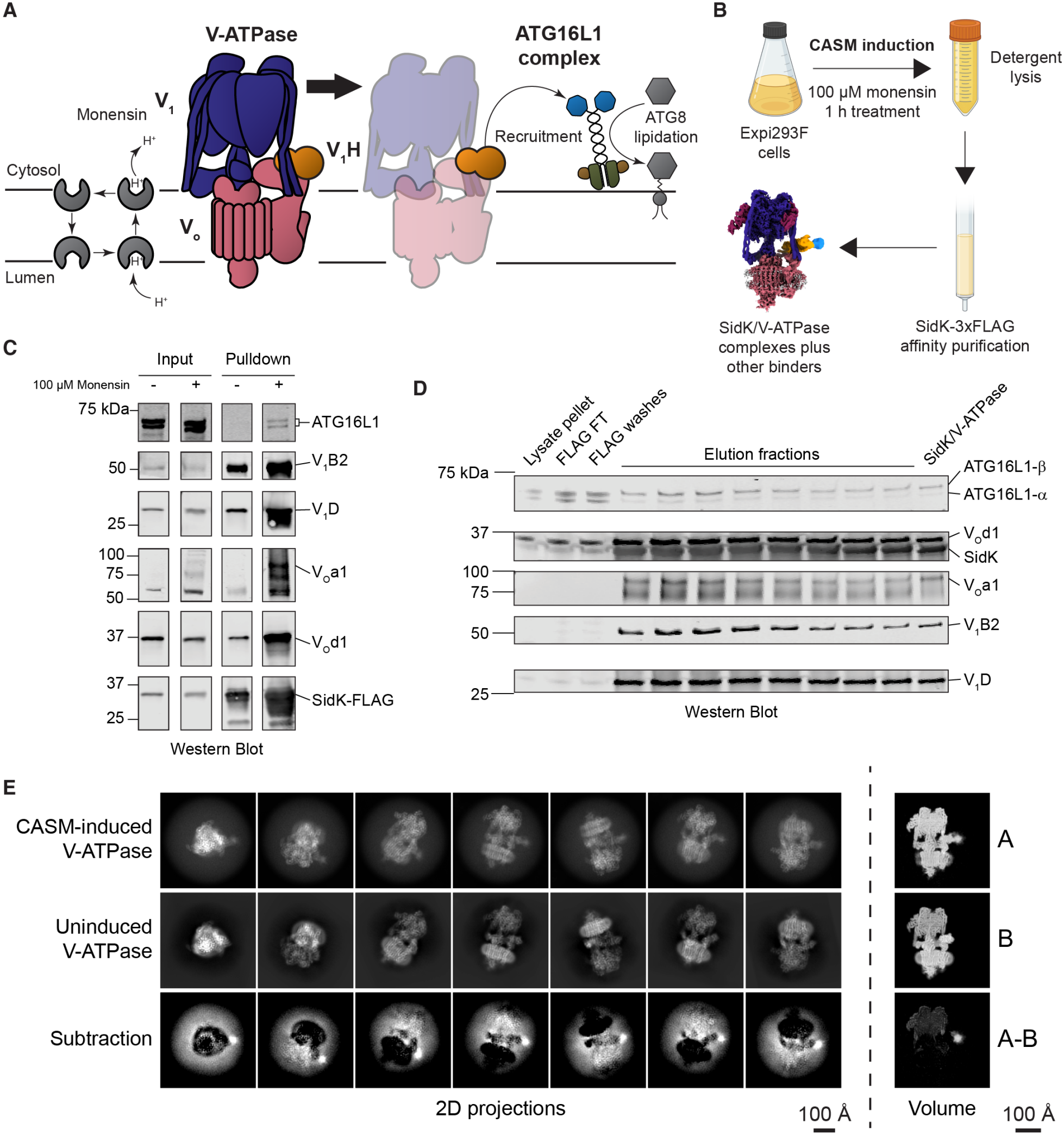
Purification of CASM-induced V-ATPases. (**A**) Schema of monensin-induced CASM. (**B**) CASM-induced V-ATPase purification schematic. (**C**) Pulldown of V-ATPases under CASM-induced and uninduced conditions western blot analysis. (**D**) Western blot analysis of CASM-induced V-ATPase purification. (**E**) Subtraction of uninduced V-ATPases from CASM-induced V-ATPases. Left of dashed line: 2D projections of rotational state 1 CASM-induced V-ATPases and rotational state 1 uninduced V-ATPases (EMD-21847); right of dashed line: volumes shown as maximum intensity projections. CASM-induced V-ATPases have an extra density next to V_1_H.

Here we describe purification of CASM-induced V-ATPase complexes and use cryo-electron microscopy (cryo-EM), in combination with cross-linking mass spectrometry and molecular dynamics simulations, to determine how ATG16L1 binds to the human V-ATPase. We show that the ATG16L1-WD40 domain directly interacts with V_1_H. Increased mEAK-7 binding during CASM suggests that the V-ATPase stalls once pH gradients are disrupted. Combined, these observations suggest the V-ATPase acts as an autonomous sensor of luminal pH and stalling is the mechanistic signal for ATG16L1 recruitment during CASM.

## Results

### Imaging CASM-induced V-ATPases by cryo-EM

The *Legionella pneumophila* effector protein SidK has nanomolar affinity for the V-ATPase and has been used to purify V-ATPases from rat brain ^26,27^, bovine brain ^28^, cultured human cells ^29^, porcine kidney ^30^, *Saccharomyces cerevisiae* ^31^, and lemons ^32^. We altered this method to purify V-ATPases from CASM-induced Expi293F cells (Fig. 1B). We verified that ATG16L1 only binds during CASM by carrying out a pulldown in the presence and absence of the ionophore drug monensin, which only showed ATG16L1 binding under monensin-containing conditions (Fig. 1C). Notably the CASM-specific β-isoform of ATG16L1, which contains an additional membrane binding helix ^33^ was enriched (Fig. 1D). V_1_ and V_O_ regions of the V-ATPase were present, indicating that the assembled complexes had been purified (Fig. 1D and fig. S1A).

Imaging CASM-induced V-ATPases showed micrographs with many V-ATPase side views (fig. S1B) measuring at ∼260 Å, consistent with previous structures ^26–30,32,34–41^. Notably, ∼13.4% of assembled V-ATPases had a strong extra density near the V_1_H subunit (Fig. 1E), which has previously been shown to cross-link with ATG16L1 ^1^. The low number of V-ATPase/ATG16L1 co-complexes could be due to (i) ATG16L1 having a relatively low affinity (∼9.2 μM) for the V-ATPase V_1_H-NTD (1-351) ^1^, (ii) V-ATPase/ATG16L1 co-complexes being denatured at the air-water interface during cryo-EM sample preparation, or (iii) ATG16L1 having many flexible and disordered regions that do not appear in reconstructions.

In addition to assembled V-ATPases, dissociated partial V_1_ complex species were observed (fig. S2A). Partial V_1_ particles were missing a catalytic V_1_AB pair and lacked peripheral stalk 3 (PS3), similar to the *Saccharomyces cerevisiae* RAVE-bound V_1_ structure ^42^. These partial V_1_ complexes are likely due to particle denaturation/dissociation during cryo-EM sample preparation. Partial V_1_ particle images were excluded from subsequent analysis.

### ATG16L1 binds all three rotational states of the V-ATPase

Images of assembled V-ATPases were selected to calculate 3D maps of the enzyme (fig. S2, B to E). Similar to previous structural studies of the V-ATPase, it was possible to separate rotational states 1, 2 and 3 of the complex and obtain high-resolution reconstructions (figs. S2B; S3, A to C; table. S1). CASM-induced V-ATPases slightly favored rotational state 2 with 29.1%, 42.5% and 28.4% in rotational states 1, 2 and 3, respectively (table S2). Further separation of V-ATPase particles allowed identification of subsets of complexes with a strong density near V_1_H in all rotational states (Fig. 2A; figs. S2C and S4, A to C). These reconstructions had nominal resolutions of 3.9 Å for state 1, 3.8 Å for state 2 and 4.0 Å for state 3 (fig. S4B and table S3).

**Fig. 2.**
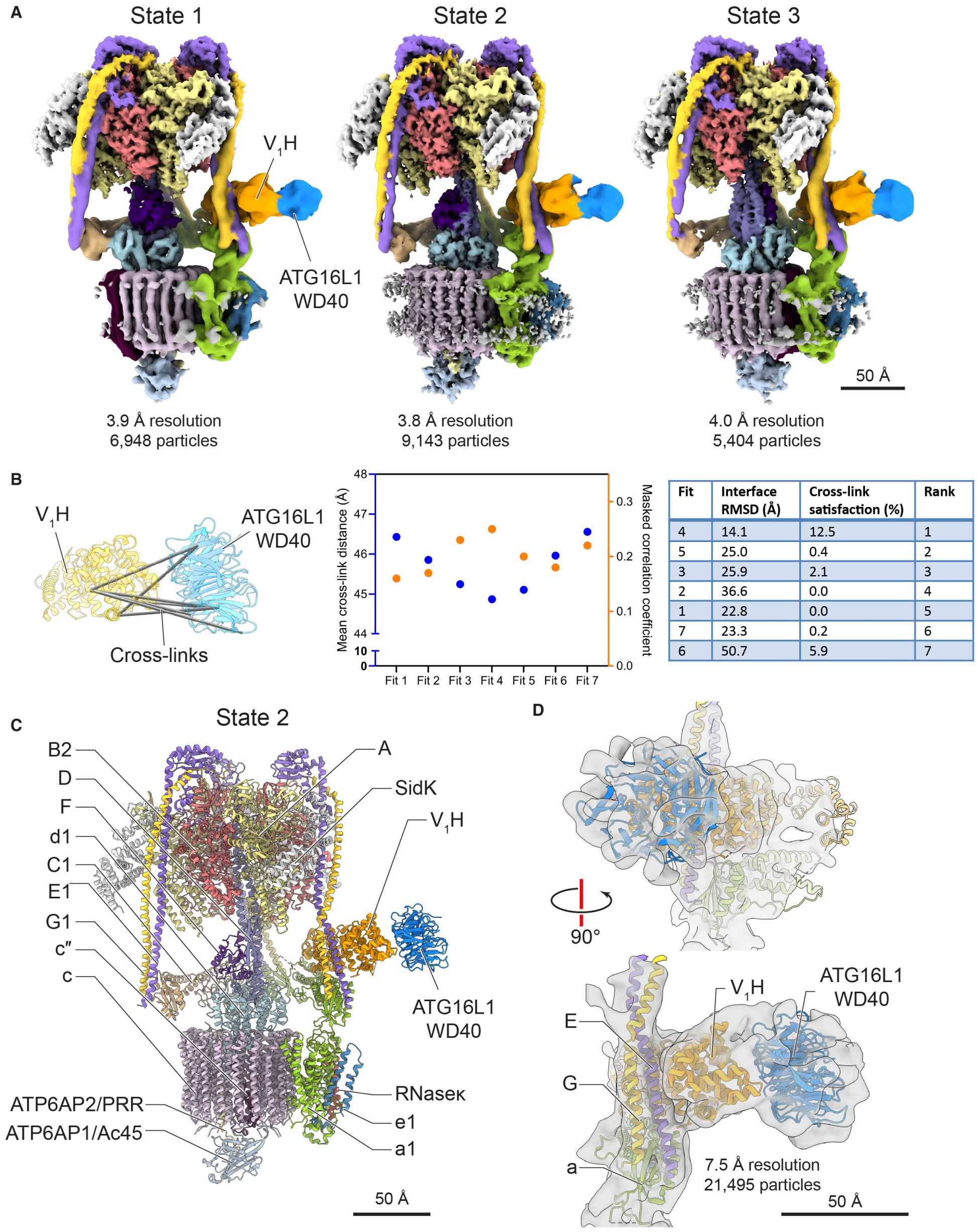
Structures of CASM-induced V-ATPases. (**A**) Structure of CASM-induced V-ATPases in all three rotational states. Resolution stated was determined by a gold-standard Fourier shell correlation. (**B**) Determination of the orientation of the ATG16L1-WD40 domain within the reconstruction density using previously published cross-linking mass spectrometry (*left* and *center*) (PXD052945 ^1^), cross-correlation (*center*) and molecular dynamics simulations (*right*). During molecular dynamics simulations the interface root-mean square deviation (RMSD) and number of frames where all cross-links were <30 Å were used as model quality metrics. The interface RMSD quantified the RMSD of the V_1_H backbone atoms after alignment on ATG16L1-WD40, quantifying the magnitude of relative rigid-body displacement at the interface. (**C**) Atomic model for CASM-induced V-ATPase in rotational state 2. (**D**) Map density (gray) and model fit for the ATG16L1-WD40 domain binding V_1_H and neighboring V-ATPase subunits.

Due to flexibility of the N-terminal domain of the V_1_H subunit (figs. S2B, C and E; S5, A and B; S6, A to E; and S7, A and B, tables S4 and S5), it was not possible to calculate a reconstruction at sufficiently high resolution to construct an atomic model of the V_1_H/ATG16L1 interaction interface in the 3D maps of intact V-ATPase. To increase the resolution of the V_1_H region of the map, we carried out particle subtraction and local refinement of the subunit at nearby subunits (figs. S2B and S8A; and table S6). This strategy involved combining all ATG16L1-bound particle images from rotational states 1, 2 and 3, which is possible because the conformational variability of V_1_H is present in all rotational states (figs. S2, B, C and E; S5, S6 and S7) suggesting V_1_H occupies a similar conformational landscape in all rotational states. The local refinement revealed that the extra density bound to V_1_H had a similar size and shape to the ATG16L1-WD40 domain (fig. S8A). Features consistent with the ATG16L1-WD40, such as the wider and bumpy bottom face and thinner top face, were apparent in the map. To construct an initial atomic model, the crystal structure of the human ATG16L1-WD40 domain (PDB ID = 5NUV) ^43^ was fitted into the map (fig. S8B). Previously acquired cross-linking mass spectrometry data ^1^ and molecular dynamics (MD) simulations were used to determine the correct rotation of the WD40 domain. This process consisted of an initial fitting of the WD40 domain within the map, which aligned the blades of the WD40 β-propellor with the blade-like densities in the reconstruction. Subsequently, models for all seven possible rotations of the WD40 domain, which has pseudo seven-fold rotational symmetry, were made by 360°/7 rotations of the WD40 model (Fit 1 to 7) (fig. S8B).

Cross-links were mapped onto the seven possible fittings of the WD40 model, cross-correlations values for the ATG16L1-WD40 domain model within the map were calculated and MD simulations were performed for each model (Fig. 2B). The initial fitting quality was assessed by calculating the mean cross-link distance. During the MD simulations, both the interface root-mean square deviation (RMSD) and the percentage of simulation time during which all cross-linked residue-pairs maintained Cα-Cα of ≤ 30 Å were monitored. Fit #4 (fig. S8B) showed the shortest mean cross-link distances in the cross-linking mass spectrometry analysis, highest cross-correlation, and during the MD simulations the lowest interface RMSD and highest percentage of cross-links satisfying the ≤ 30 Å constraint. Notably, fit #4 places residues K490 and F467 of ATG16L1, which are required for CASM ^25^, close to the apex of V_1_H. The WD40 domain binding was investigated using a 100 ns MD simulation of the WD40 domain to identify stable binding pockets near K490 and F467 (fig. S9A). This MD simulation revealed that there is a stable binding pocket of ∼280 Å^3^ next to residues K490 and F467 of the ATG16L1-WD40 domain (fig. S9B). Flexible refinement of AlphaFold3 models consisting of wild-type sequence proteins with ISOLDE ^44^ led to the final model (Fig. 2C and D). Therefore, a combination of single-particle cryo-EM, cross-linking mass spectrometry and MD simulations enables construction of an atomic model of the V_1_H/ATG16L1-WD40 domain interface

### The ATG16L1-WD40 domain interacts with the dynamic apex of V_1_H

Residues 17-120 of V_1_H exhibit low local resolution in the cryo-EM map, indicative of conformational flexibility (figs. S5B; and S7, A and B). Consistent with this, MD simulations of V_1_H bound to the ATG16L1-WD40 domain revealed substantial mobility of residues 17-120 of V_1_H (Fig. 3A), with displacements up to ∼15 Å (fig. S9C). When viewed at a high density threshold, a strong density remained around residues 32-44 of V_1_H in the ATG16L1-WD40-bound V_1_H cryo-EM map, suggesting it is the most stable point of contact in the interface (fig. S10A). V_1_H residues 32-44 consist of an α-helix followed by a loop. Conservation analysis with ConSurf (fig. S10, B and C) ^45–50^ showed that Y36 had the highest conservation in the V_1_H/ATG16L1-WD40 interface suggesting it is important for the V_1_H/ATG16L1-WD40 protein-protein interaction. This investigation was followed by an in silico mutation to alanine screen for V_1_H residues with high conservation. The in silico screen was performed using the 100 ns V_1_H-NTD and ATG16L1-WD40 fit #4 trajectory using the Molecular Mechanics/Generalized Born Surface Area (MM/GBSA) method. ΔΔG was calculated by subtracting the ΔG_wild-type_ from the ΔG_mutant_, with a larger positive ΔΔG corresponding to a destabilizing mutation. This screen suggested Y36A is a hot-spot residue candidate as ΔΔG >2 kcal/mol (fig. S10D) ^51–54^.

**Fig. 3.**
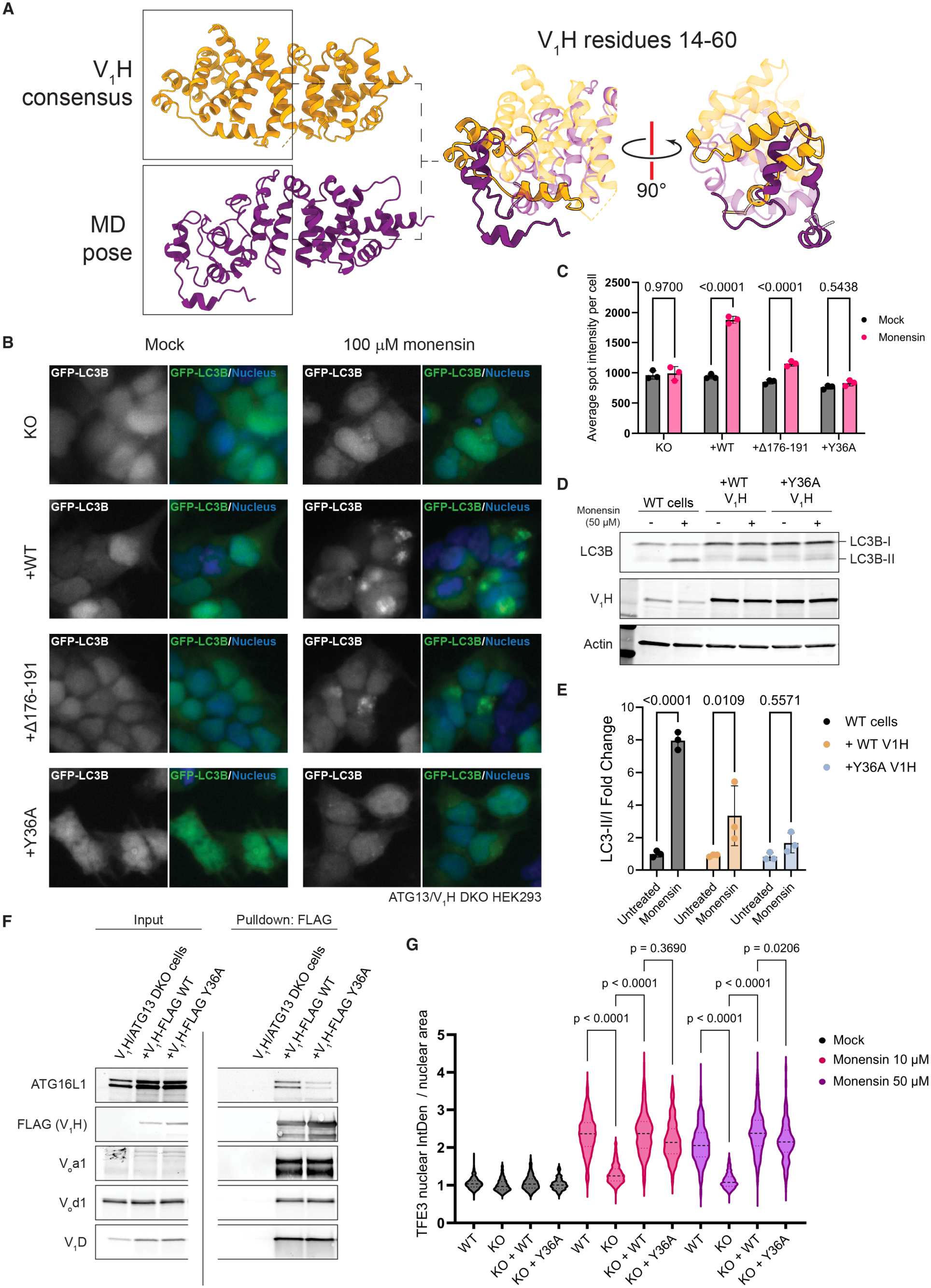
Validation of V_1_H and ATG16L1-WD40 domain interaction. (**A**) Comparison of V_1_H models from cryo-EM (PDB ID = 33YX) and molecular dynamic’s simulation of V_1_H and the ATG16L1-WD40 domain. (**B**) Representative images of ATG13/V_1_H DKO HEK293 cells transfected with V_1_H constructs: KO, WT, Δ176-191 and Y36A, under mock and CASM-induced 100 μM monensin conditions. (**C**) Quantification of the average spot intensity of (B). Bars show mean ± SD; n=3 technical replicates. Two-way ANOVA with Tukey’s multiple comparisons. (C), (E) and (G): P-values are shown above connecting lines. (**D**) Western blot of ATG13/V_1_H DKO HEK293 cells transfected with WT or Y36A V_1_H constructs under mock and CASM-induced conditions. (**E**) Quantification of (D). Bars show mean ± SD; n=3 biological replicates. Two-way ANOVA with Tukey’s multiple comparisons. (**F**) Immunoprecipitation of WT or Y36A V_1_H-FLAG constructs from ATG13/V_1_H DKO HEK293 cells analyzed by western blot. Constructs were transfected 48 hours prior to lysis. Cells were treated with 100 μM monensin 1 hour before lysing. (F) Cropped to remove irrelevant lanes. (**G**) TFE3 nuclear relocalization index of cells transduced with WT or Y36A V_1_H after CASM induction with 10 or 50 μM monensin. Kruskal-Wallis test with Dunn’s multiple comparisons test.

Orthogonally, in-cell fluorescence assays validated the model of the V_1_H/ATG16L1-WD40 interaction (Fig. 3B). V_1_H constructs were transfected into a ΔATG13/ΔV_1_H double knockout HEK293 cell line (fig. S11, A to C) and either ethanol (mock) or monensin was added to induce CASM. ATG13 deficiency abolishes canonical macroautophagy, ensuring all LC3B lipidation is a result of CASM ^55^. A Δ176-191 V_1_H mutant was used as a positive control as it has been shown to reduce ATG16L1 binding and LC3B lipidation ^1^. In the assay, cells showed similar levels of GFP-LC3B relocalization upon monensin treatment in unreconstituted and V_1_H Y36A reconstituted cells (Fig. 3C). This shows that the V_1_H Y36A mutation inhibits the interaction between V_1_H and the ATG16L1-WD40 domain and prevents CASM in cells.

To validate this assay, endogenous LC3B lipidation was quantified by western blotting. Reconstitution with WT V_1_H resulted in a significant increase in LC3B lipidation, whereas this response was abolished in cells expressing the Y36A mutant (Fig. 3D and E). The Y36A V_1_H mutant also showed impaired binding to ATG16L1 in immunoprecipitation assays (Fig. 3F). A V_1_H Y36A/Δ176-191 double mutant was also deficient in ATG16L1 binding and LC3B lipidation (fig. S12, A to E). Domain swapping experiments between ATG16L1 and ATG16L2 show the coiled-coil is essential for CASM ^56^. The ATG16L1 coiled-coil has been shown to cross-link with V_1_H residues 176-191 ^1^. Y36 and the loop formed from residues 176-191 of V_1_H are ∼40 Å apart; at the closest point to residue 176 the density corresponding to the WD40 domain is ∼25 Å away. This distance puts the 176-191 loop outside the expected interaction range (>6 Å for hydrogen bonds and van der Waals interaction ^57,58^) with the ATG16L1-WD40 domain. Combining this information, suggests that Y36 and residues 176-191 participate in independent interaction interfaces.

We investigated whether the Y36A V_1_H mutant affected CASM-dependent signaling. CASM causes relocalization of TFE3 and TFEB from the cytoplasm to the nucleus. TFE3 and TFEB induce transcription of autophagic and lysosomal genes which facilitate the generation of new lysosomal compartments ^8,9,59,60^. Transduction of the Y36A V_1_H mutant into ΔV_1_H HEK293 cells led to reduced TFE3 nuclear intensity following either 10 or 50 μM monensin treatment when compared to reconstitution with WT V_1_H (Fig. 3G and fig. S13), showing that downstream effects of CASM are reduced by the Y36A V_1_H mutation.

To further validate the interaction interface, a similar conservational analysis with ATG16L1 was performed (fig. S14A and B). Notably, there is a β-strand on the outer edge of the WD40 domain with higher conservation than other outer β-strands. Singular amino acid mutations to alanine were made for conserved residues in the interface based on the cryo-EM structure, the conserved outer β-strand and conserved residues in the coiled-coil domain which has previously been shown to interact with V_1_H ^1^. Mutant ATG16L1 constructs were transfected into ΔATG13/ΔATG16L1 cells. None of the conserved residues in the coiled-coil domain showed an effect on CASM activity, suggesting that they are not involved in the interaction with V_1_H (figs. S14C and S15A). However, most mutants in the conserved β-strand and V_1_H/WD40 interface reduce GFP puncta formation (figs. S15, B and C; S16, A to D), suggesting that these amino acids are important for the interaction of the ATG16L1-WD40 domain with V_1_H that is required for CASM. This is particularly notable as WD40 domains, such as the clathrin N-terminal domain, are structurally plastic and mutations often do not lead to large effects ^61^.

### MTOR associated protein, eak-7 homolog (mEAK-7) binds at increased amounts suggesting V-ATPase stalling during CASM

In addition to ATG16L1 binding, mEAK-7 was also identified as a V-ATPase binding partner in the CASM-induced cryo-EM dataset (Fig. 4A and table S7). Notably, mEAK-7 is present at a similar ratio for CASM-induced with an ATG16L1-WD40 density (47.6%) and those without (46.8%) (table S1). mEAK-7-bound to the V-ATPase has been shown to only bind rotational state 2 in *H. sapiens* ^28,30,41^. mEAK-7 binding does not affect V-ATPase ATP hydrolysis ^28,30^. Additionally, ATP hydrolysis may facilitate dissociation of mEAK-7 from the V-ATPase complex ^30^. When hydrolyzing ATP there is no prolonged rotational state 2 binding interface available and bound mEAK-7 dissociates. A ∼10-fold increase of bound mEAK-7 (19.9% of particles) was observed when compared to previous datasets (∼2% of particles in native purifications ^28,30,41^) (table S1). To verify that this increase in the amount of mEAK-7-bound to V-ATPases was due to CASM induction co-immunoprecipitation mass spectrometry was carried out. There was an increased amount of both ATG16L1 and mEAK-7 under monensin induced CASM when compared to uninduced conditions (Fig. 4B).

**Fig. 4.**
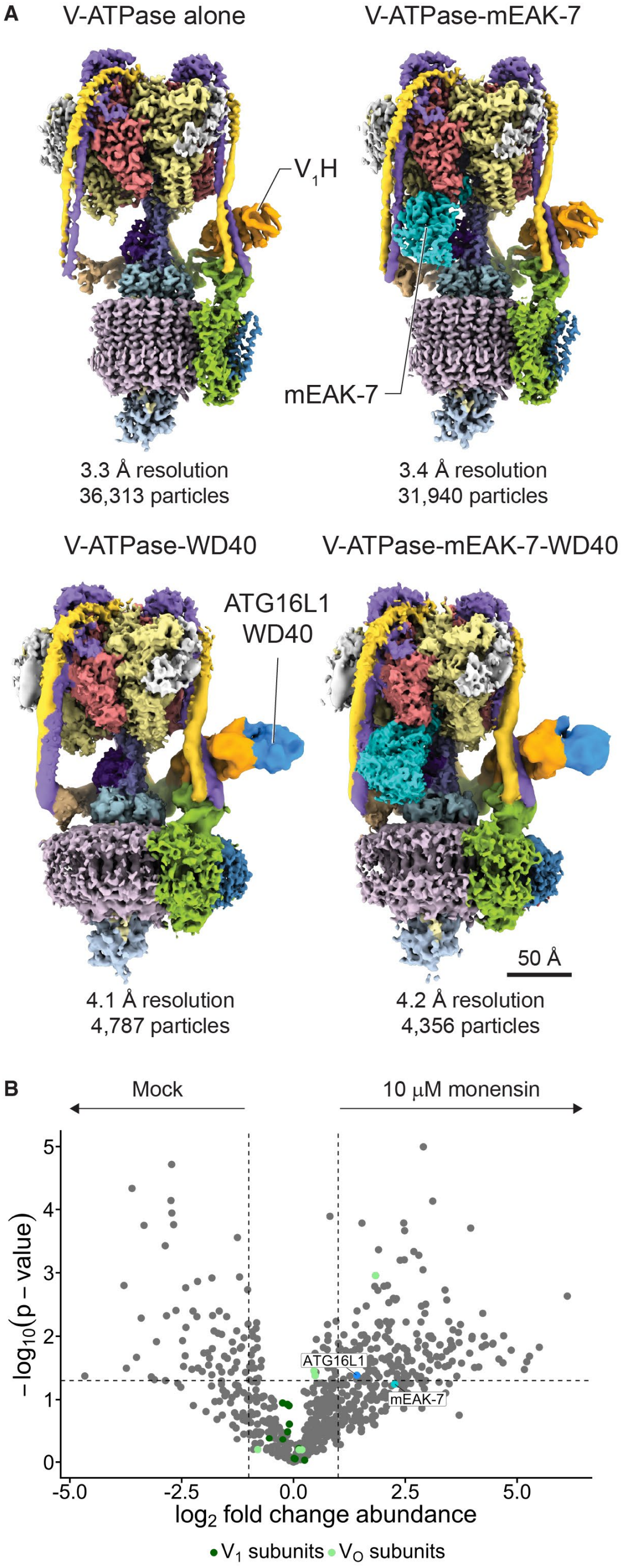
During CASM an increased amount of mEAK-7 binds the V-ATPase suggesting stalling. (**A**) Structures of all rotational state 2 CASM-induced V-ATPase complex compositions. (**B**) Mass spectrometry analysis of immunoprecipitated V-ATPases under CASM-induced and uninduced conditions plotting log_2_ fold change label-free quantification (LFQ) against -log_10_ p-value.

## Discussion

We determined structures of the V-ATPase bound to the WD40 domain of ATG16L1, with the V-ATPase in all three rotational states. The observation that ATG16L1 can remain bound to any rotational state of the V-ATPase suggests that its binding will not inhibit catalysis by locking the enzyme in one state. The position of the V_1_H subunit was highly heterogeneous; structural flexibility of the N-terminal binding interface of the V_1_H subunit was also observed. Information from cross-linking mass spectrometry, as well as MD simulations, overcame these intrinsic limitations to cryo-EM of large, flexible protein assemblies (interacting with moderate affinity) to build more accurate atomic models. The resulting model was then validated by mutational analysis. Our observation that the ATG16L1-WD40 domain interacts directly with V_1_H is in line with previous observations that the WD40 domain is essential for CASM ^25^ and that ATG16L1 interacts with V_1_H ^1^. There was not a large conformational change in V_1_H when it interacts with the ATG16L1-WD40 domain. Instead, the positional heterogeneity is preserved despite WD40 domain binding. This finding suggests that while V_1_H is capable of interaction with the ATG16L1-WD40 domain, additional interactions are responsible for forming a stable ATG16L1/V-ATPase complex. Notably, the ATG16L1 coiled-coil domain cross-links with the flexible 176-191 loop of V_1_H (not resolved in structure) and the CASM-proficient β-isoform of ATG16L1 has an additional membrane binding α helix ^33^. We suggest that the combined avidity of these interactions is responsible for formation of a stable ATG16L1/V-ATPase complex. The rotation of the rotor subcomplex of active V-ATPases could be sufficient to destabilize the interaction to release ATG16L1, and indeed activity of the V-ATPase in vitro decreases ATG16L1 binding ^1^. This observation suggests a V-ATPase-intrinsic model of CASM, as neutralized lysosomal pH increases the probability of the V-ATPase switching to an inactive mode ^62^. Additional evidence for stalled V-ATPases after pH gradient collapse comes from the observation of increased mEAK-7 binding after pH gradient collapse. Although mEAK-7 only binds rotational state 2 of the V-ATPase, it does not substantially inhibit V-ATPase activity, and dissociates if the V-ATPase hydrolyses ATP and rotates ^30^. Thus, the increased mEAK-7 binding implies decreased rotation. There was a modest bias towards rotational state 2 in the dataset of CASM-induced V-ATPase, which is consistent with increased mEAK-7 binding compared to other datasets.

The lack of structural information about the V-ATPase/ATG16L1 interaction has been a major barrier to progress in the CASM field. This study describes mutants of V_1_H that inhibit binding. A common polymorphism in ATG16L1 that is associated with inflammatory bowel disease (T300A) ^63,64^ confers strong heterozygous advantage to survive bacterial infection ^65^. This phenotype is potentially linked to CASM, and the present study provides the means to answer this question definitively.

Additionally, the structure and MD simulations described here identify a ligand-accessible pocket within the ATG16L1-WD40 domain at the V_1_H interaction interface. Although WD40 domains are typically considered challenging targets due to their role as protein–protein interaction scaffolds, several β-propeller proteins (including WD Repeat Domain 5 (WDR5) and embryonic ectoderm development (EED)) have been successfully targeted by small molecules that bind defined peptide-recognition pockets ^66^. Consistent with this, systematic studies indicate that a subset of WD40 domains harbor druggable sites ^67^. The pocket identified here therefore represents a potential opportunity to selectively modulate CASM, paving the way for the development of CASM activators and inhibitors. These could be of therapeutic benefit, for example in Follicular Lymphoma ^10^. These molecules would also be of major importance to the wider autophagy field, as in many cases there is no convenient way to distinguish between CASM and effects of canonical autophagy.

## Acknowledgments

The authors thank the following: Peter Rosenthal, Steve Gamblin, Peter Cherepanov and Sharon Tooze from the Francis Crick Institute; Helen Flynn and Mark Skehel from the Francis Crick Institute Proteomics team; Ming Jiang and Michael Howell from the Screening and Automated Science STP at the Francis Crick Institute; Molly Strom from the Francis Crick Institute Cell Sciences – Viral Vector Core; Jiri Zahradnik, Petr Kolenko, Moushmi Goswami, Prokopios Andrikopoulos and Agathe Subtil for scientific discussion of V-ATPase specific host-pathogen interactions and molecular dynamics simulations.

## Funding

The Francis Crick institute receives core funding from Cancer Research UK CC2087, the UK Medical Research Council CC2087, and the Wellcome Trust CC2087 (JLC, RJM, CFN, LJT, PDB, BM, MS, AN, RBa, YMY, CS, RU and RBe). The Francis Crick Structural Biology CC1068, Scientific computing CC1241 and Screening & Automated Science Science Technology Platforms CC1071 were used for this work.

Wellcome Trust grant 303026/Z/23/Z (AGW)

For the purpose of Open Access, the author has applied a CC BY public copyright license to any Author Accepted Manuscript version arising from this submission.

## Author contributions

Conceptualization: JLC, LJT, JLR, RBe

Methodology: JLC, AN, RBa, YMY, RU, AGW, JLR

Investigation: JLC, RJM, CFN, PDB, BM, LJT, AGW, MS

Visualization: SFB, MJM, JLS, EH

Funding acquisition: SJE, MJM, JLS, EH

Supervision: CS, CO, RBe

Writing – original draft: JLC, RBe

Writing – review & editing: All

## Declaration of interests

The authors declare no competing interests.

## Data, code, and materials availability

Cryo-EM maps were deposited to the Electron Microscopy Data Bank (EMDB) and atomic models were submitted to the Protein Data Bank (PDB). All EMDB and PDB submissions, including focused and consensus refinements, are linked and available through the following EMDB accession codes. Accession codes for ATG16L1-WD40-bound V-ATPase rotation states are found at EMD-59729 (State 1), EMD-59782 (State 2) and EMD-59790 (State 3). The focused refinement of the consensus ATG16L1-WD40 domain and V_1_H can be found at EMD-59707; the V_1_H consensus and unbound data are EMD-59675 and EMD-59969 respectively. Rotational state 2 complexes with and without mEAK-7 and ATG16L1-WD40 can be found at EMD-59769 (State 2 Apo-Apo), EMD-59775 (State 2 mEAK-7-Apo), EMD-59797 (State 2 Apo-ATG16L1-WD40) and EMD-59805 (State 2 mEAK-7-ATG16L1-WD40). Consensus rotational state structures are available at EMD-59715 (State 1), EMD-59744 (State 2), EMD-59758 (State 3). Consensus rotational state structures in V_1_H-P and V_1_H-D conformations are available at EMD-59889 (State 1 V_1_H-P), EMD-59896 (State 1 V_1_H-D), EMD-59902 (State 2 V_1_H-P), EMD-59908 (State 2 V_1_H-D), EMD-59914 (State 3 V_1_H-P) and EMD-59921 (State 3 V_1_H-D). ATG16L1-WD40-bound rotational state structures in V_1_H-P and V_1_H-D conformations are available at EMD-59928 (State 1 V_1_H-P), EMD-59935 (State 1 V_1_H-D), EMD-59942 (State 2 V_1_H-P), EMD-59951 (State 2 V_1_H-D), EMD-59959 (State 3 V_1_H-P) and EMD-59966 (State 3 V_1_H-D).

## Materials and Methods

### Plasmids

All whole plasmids were sequenced by FullCircleLabs (https://fullcirclelabs.bio/services). The plasmid pYMA9 contains a 6xHis-SUMO-SidK(1-278)-3XFLAG construct (Based on backbone from *Zhao et al 2017.* ^40^.

### Generation of HEK293 ATG13/ATP6 DKO cell lines

A To KO ATP6V1H in HEK293 ATG13 KO GFP-LC3B cells (a kind gift from O. Florey), we used CRISPR-Cas9 to target exon 5 with multiple guide RNAs (GGAUCCUGGCGAUUCAACAU, UCUGCCAAUGUUGAAUCGCC, AUUCAACAUUGGCAGAAAGU). Single cell clones were selected, and the successful KO clones were validated by western blotting and Sanger sequencing (Synthego ICE Analysis Tool).

### Expression of SidK constructs

BL21-CodonPlus(DE3)-RIPL competent cells (Agilent) were transformed using either the pYMA9 plasmid according to the manufacturer’s protocol. Briefly, competent cells were thawed on ice. 2 µl of 1:10 dilution of the provided β-mercaptoethanol was added to each aliquot of competent cells. 1-50 ng of expression plasmid was added to each tube and mixed by swirling/flicking the tube gently. Solutions were incubated on ice for 30 minutes. Each transformation reaction was incubated at 42 °C in a heat block for 20 seconds. Solutions were then incubated on ice for 2 minutes followed by addition of 0.9 ml of preheated (37 °C) SOC/LB medium to each reaction. Each reaction was incubated at 37 °C for 1 hour with shaking 200 rpm. Using a sterile spreader 100 µl, 200 µl or 700 µl were spread onto LB agar plates which contained 50 µg/ml kanamycin and 50 µg/ml chloramphenicol. Individual colonies were picked and grown up in 5 ml 2YT/LB supplemented with 50 µg/ml kanamycin and 50 µg/ml chloramphenicol overnight. The following day 5 ml of overnight culture was used to inoculate 1 L of autoinduction media. Autoinduction media used a base of 2YT media supplemented with 25 mM (NH_4_)_2_SO_4_, 50 mM KH_2_ PO_4_, 50 mM Na_2_HPO_4_, 3 mM glucose, 6 mM α-lactose, 1 mM MgCl_2_, 100 µg/ml kanamycin, 100 µg/ml chloramphenicol. Autoinduction cultures were grown at either 16 °C over the weekend or 37 °C overnight with 200 rpm shaking. Cultures were harvested by centrifuging at 4,000 g, 4 °C for 20 mins. Supernatant was removed. Cell pellets were resuspended in 40 ml PBS-A per 1 L of culture and transferred to 50 ml Falcon tubes. Cultures were pelleted by centrifuging at 4,000 g, 4 °C for 20 mins. Supernatant was then removed and pellets were snap frozen in liquid nitrogen and stored at -70 °C.

### Purification of SidK constructs

Buffers used:

Buffer A – 50 mM Tris-HCl pH 8.0 at 4 °C, 300 mM NaCl, 40 mM Imidazole, 10 % glycerol (v/v). 0.22 µm filtered.

Buffer B – 50 mM Tris-HCl pH 8.0 at 4 °C, 300 mM NaCl, 500 mM Imidazole, 10 % glycerol (v/v). 0.22 µm filtered.

Lysis buffer – 40 ml Buffer A, 1:250 protease inhibitor cocktail (Sigma Aldrich), 5 µl turbonuclease

Tris buffered saline (TBS) – 50 mM Tris-HCl pH 8.0 at 4 °C, 150 mM NaCl, 5% glycerol. 0.22 µm filtered.

Pellets were thawed on ice for 30 mins and resuspended 40 ml lysis buffer per 1 L of culture. Lysis solution was sonicated in a beaker on ice while stirring using Branson 101-063-969R Sonifier sonicator at 12 % with a 5 sec on, 5 sec off cycle setting. Lysate was spun at 40,000 g for 1 hour at 4 °C. The supernatant was filtered through a 0.45 µm filter to remove insoluble material. The soluble fraction was then loaded onto a gravity flow column with 5 ml Ni Sepharose ™ 6 Fast Flow resin (cytiva). Flow-through was collected and recirculated on the column 2-3 times. The column was then washed with 20CV buffer A. Protein was eluted from the column using 4 CV buffer B. Eluate was then added to a dialysis cassette and 75 µl of 4 mg/ml His-x6-Ulp1 was added to cleave the SidK constructs Hisx6-SUMO tag. Eluate was dialyzed against 2 L TBS + 1 mM DTT overnight. Resin was washed extensively (5CV) with buffer B to remove remaining His-tagged SidK protein from the column. The column wash incubated in TBS overnight. The following day, eluate was dialyzed against 1 L TBS for 2 hours and then 1 L TBS for 45 minutes. Dialyzed eluate was then filtered with a 0.22 µm filter and applied to the cleaned column. SidK was then eluted from the column with Buffer A until the A_280_ was close to 0 and collected into a Amicon ® Ultra – 4 10,000 nominal molecular weight limit (NMWL) and concentrated. Concentrated protein was buffer swapped into TBS + 5% glycerol by addition of buffer and concentration (1:10 ratio eluate:TBS + 5% glycerol). Protein was aliquoted and then snap frozen in liquid nitrogen and stored at -70 °C.

### Purification of V-ATPase

Buffers used:

Lysis buffer - 50 mM HEPES pH 7.4, 150 mM NaCl, 1 mM TCEP, 1% (w/v) GDN, 1:250 protease inhibitor (Sigma Aldrich)

3 critical micelle concentration (3CMC) wash buffer - 50 mM HEPES pH 7.4, 150 mM NaCl, 1 mM TCEP, 0.0063% (w/v) GDN

Expi293F cells were grown in Expi293F freestyle media to a density of ∼4.0×10^6^ cells/ml. Monensin was added to a final concentration of 100 µM and incubated at 37 °C, 130 rpm, 8% CO_2_ for 1 hour. Cells were harvested by centrifuging at 2,000 g for 10 mins at 4 °C. Cells were resuspended in PBS-A and transferred to 50 ml Falcon tubes. Cells were pelleted by centrifuging at 2,000 g for 10 mins at 4 °C. Pellets were then snap frozen in liquid nitrogen and stored at -70 °C.

FLAG purification: Pellets were thawed on ice and resuspended in lysis buffer, then incubated overnight on a roller at 4 °C. The insoluble fraction was separated by centrifugation at 4,000 g, for 20 mins at 4 °C. The supernatant was then incubated with SidK-3XFLAG while rolling at 4 °C for 3 hours. M2 FLAG resin slurry (ThermoFischer) was then added and incubated at 4 °C while rolling for 2 hours. FLAG resin was then collected in a gravity flow column. The gravity flow column was then washed three times with 7.5 CV 3CMC wash buffer. Protein was then eluted at room temperature with 6 x 1.0 ml 150 µg/ml 3xFLAG peptide, with each elution being swirled for 5 mins. Protein elution fractions were then concentrated using a Vivaspin 500 100,000 MWCO concentrator by spinning at 12,000 g, 4 °C.

### Cryo-electron microscopy sample preparation

Quantifoil R 2/2, UT 200 Mesh, Copper + 2 nm carbon grids (Cat. # Q100CR2-2NM) were glow discharged in air using a EMITECH K100X glow discharger at 30 mA for 60 s. Samples were frozen using a Vitrobot Mark IV. 4 μl of protein solution (A_280_, = 10.5) was added to the grid and samples were plunge-frozen in liquid-nitrogen cooled liquid ethane using the following settings: 20 or 30 second wait time, 3 second blot time, blot force -10.

### Cryo-electron microscopy data collection

Initially, grids were screened on a ThermoFisher Glacios electron microscope operating at 200 kV using a Falcon III detector to check ice and particle quality. Movies were acquired in the linear mode with 10 frames, x92,000 magnification and a calibrated pixel size of 1.588 Å using the Thermo Scientific EPU software. The rate was 97.61 e^-^ /pixels/s with a total exposure of 45 electrons/A^2^.

Subsequently two grids were imaged with a ThermoFisher Titan Krios2 electron microscope operating at 300 kV using a Falcon 4i direct electron detector and Selectris energy filter with 10 eV slit width. Movies were acquired at a x130,000 magnification and a calibrated pixel size of 0.95 Å/pixel in electron event counting mode and subsequently averaged into 36 frames using the Thermo Scientific EPU software. The rate total exposure of 45.64 electrons/A^2^ with an exposure time of 5.27 seconds (∼8.66 e^-^/Å^2^/s). 41,454 and 34,019 micrographs were collected on grid 1 and 2 respectively resulting in 75,473 micrographs (grid 1 = 41,454 grid 2 = 34,019) collected in total.

### Cryo-electron microscopy data processing

Data processing was carried out in cryoSPARC live and cryoSPARC v4.7 (fig. S2) ^68^. Patch motion correction and patch CTF estimation were performed in cryoSPARC live then all other processing was performed in cryoSPARC (fig. S2A). Images from both grids were combined using the exposure sets tool. Based on dataset inspection micrographs with a CTF fit of >10 Å were removed using manually curate exposures job as most of these exposures contained drift or cracked carbon film/ice. Exposures were then further split into 24 batches containing 3,000 micrographs using the exposure sets tool.

For the assembled V-ATPase 2,023 side views with a clear micelle and V_1_ density were picked manually to train Topaz. Topaz was trained on the 2,023 manually picked side views with the estimated particle diameter set to 260 Å and the expected number of particles set to 50 with the downsampling mode set to auto and all other settings set to default. A subset of 3,000 micrographs had particles picked using Topaz using an estimated particle diameter of 260 Å and extraction threshold of -6. Particles were extracted with a box size of 448 pixels and Fourier Cropped to 112 pixels. 2D classification with 100 classes and a circular mask diameter of 300 Å was used to check particle quality. During 2D classification there were classes which corresponded to assembled V-ATPase side views as well as partial V_1_ structures. Ab-initio models were generated for the assembled V-ATPase and partial V_1_ using 4,494 particles and 5,329 particles respectively. This was validated further by training topaz models on these curated assembled V-ATPase and partial V_1_ particle sets and picking on all exposures. Particles were extracted with a 448-pixel box size and independent non-uniform (NU) refinements of assembled V-ATPase (151,935 particles) and partial V_1_ particles using their corresponding ab initio volumes as inputs were carried out. By comparing to previously solved V-ATPase maps it was confirmed that the partial V_1_ maps were lacking peripheral stalk 3 as well as a catalytic V_1_AB pair and assembled V-ATPases contained all subunits (including V_1_H and mEAK-7 as well as an extra density next to V_1_H).

3D classification using 3 classes and a filter resolution of 6 Å was used to separate the rotational states from the 151,935 assembled V-ATPase particles. Each rotational state was independently refined using NU refinement. All particles contributing to rotational state maps were corrected using local motion correction. Using manually curate exposures, exposure sets tool and exposure group utilities a set of 3,000 exposures with >5 particles was made. Particles were re-extracted using a 448-pixel box size and subject to further 2D classification. 2D classes with high resolution features from 15 side and 1 top view class were selected, resulting in a larger and cleaner 8,925 assembled V-ATPase particle dataset. Topaz was then retrained on the 8,925 assembled V-ATPase particle dataset with an estimated particle diameter of 260 Å and expected number of particles set to 50 using the curated micrographs. Particles were picked from the cleaned micrograph subset (CTF fit <10 Å). Particles were picked and locations were output using topaz extract jobs using an estimated particle diameter of 260 Å and a particle threshold of -6. Topaz picks were manually inspected using the inspect particle picks job to ensure all V-ATPase side views were picked. Particles were extracted from micrographs using a box size of 448 pixels giving an initial population of 1,714,684 particles picked from 71,110 micrographs.

To clean particles heterogeneous refinement was carried out using one V-ATPase input volume and 4 noise classes. Noise classes were generated by cancelling an ab initio job after the first iteration and marking the job as complete. Particle quality of the V-ATPase volume class was then checked using 2D classification with 100 classes and a circular mask diameter of 350 Å (no further selection). Another round of heterogeneous refinement and 2D classification were run to give a consensus V-ATPase volume with 471,422 particles (a further round of heterogeneous refinement resulted in ≥90% of particles in the V-ATPase class, thus further cleaning was deemed unnecessary). Particles from classes which corresponded to partial V_1_ molecules were removed using the select 2D classes job. Using the volume from the previous heterogeneous refinement and particles from the select 2D classes (no partial V_1_), particles were aligned using NU refinement.

Particles were processed using the Local Motion correction job using an extraction box size of 448 pixels. The cleaned consensus particle set was subject to NU refinement with minimize over per-particle scale factors turned on. To separate out rotational states and remaining junk particles 3D classification was run with 4 classes, a filter resolution of 6 Å, with the per-particle scale factors set to input mode. Each rotational state map was independently subject to the following pipeline: Local CTF refinement, NU refinement, Global CTF refinements with 2 iterations and fit anisotropic magnification turned on, NU refinement, Global CTF refinement with Fit Tilt and Fit Trefoil turned off and Fit spherical aberration and Fit Tetrafoil turned on followed by a final NU refinement. Particles were separated based on their per-particle scale factors into two subsets, as they had a bimodal per-particle scale factor distribution, using the subset particles by statistic job. High per-particle scale particles were subject to 2D classification to check particle quality as well as NU refinement giving a consensus assembled V-ATPase structure with 160,486 particles.

To generate final consensus rotational state maps 3D classification with 3 classes and the per particle mode set to input was applied providing 160,486 particles (fig. S2B). Subsequently, each map was refined using NU refinement with per particle optimization turned on. Particle subtraction, reconstruction only and local refinement were performed focusing on V_1_, V_o_ and the peripheral stalks. Particle subtraction was followed by a reconstruction to check that the particle subtraction correctly subtracted density. Subtracted particles were then locally refined, unsharpened and sharpened locally refined maps were then inspected to assess whether sharpening improved side chain density. Local refinements were combined in ChimeraX using the volume maximum command to give the final composite maps (table S2), if sharpening improved side chain shape composite maps of both the sharpened and unsharpened focused refinements were made.

To generate rotational state 2 maps with and without mEAK-7, the particles from the consensus rotational state 2 map were further classified using 3D classification with 2 classes and a 20 Å filter resolution and per-particles set to input (fig. S2B). Subsequently, each map was refined using NU refinement with per particle optimization turned on. Particle subtraction, reconstruction only and local refinement were performed as above focusing on V_1_ + mEAK-7 (minus SidK), V_o_ and the peripheral stalks, locally refined maps were then combined into composite maps (Fig. 4A and table S7), as above.

To separate out ATG16L1-bound V-ATPases, particle subtraction and local refinement focusing on the PS + WD40 and V_1_H + WD40 was iterated using all 160,486 consensus assembled V-ATPase particles (fig. S5A and table S6). Local resolution estimation was performed on the consensus reconstruction (fig. S5B). Masks were generated using ChimeraX and cryoSPARC. Briefly, masks were made either using the shape command to generate a cylinder or they were generated using the molmap command (maps simulated at 8-20 Å) on a combined model of the human rotational state 1 map (PDB ID = 6WM2) and human ATG16L1-WD40 domain (PDB ID = 5NUV). After making a volume in ChimeraX the volume was resampled onto the same grid as the V-ATPase reconstructions and imported into cryoSPARC and soft padded by ∼5 × (resolution/pixel size (Å)) pixels using the volume tools job. Particle subtraction and local refinement was performed focusing on the peripheral stalks then subsequent local refinements were performed focusing on the V_1_H-NTD, N-terminal regions of V_1_E, V_1_G1 and V_o_a1, and the extra density near V_1_H (V_1_H+WD40). 3D classification was iterated to separate out a clean set of 21,495 particles which contribute to the final WD40 bound V-ATPase reconstruction (Fig. 2D and table S6). This gave the consensus V_1_H + WD40 (figs. S2B and S8A) (containing V_1_H-NTD, V_1_E1, V_1_G1, V_o_a1) reconstruction for which local resolution estimation was also calculated (fig. S7B), residues 17-120 of V_1_H had a lower estimated resolution (9 to 11 Å) compared to the rest of V_1_H (7 Å) showing heterogeneity of the apex of V_1_H. Similar analysis of the unbound 138,991 particles was performed showing residues 17-120 of V_1_H had a lower estimated resolution (5 to 8 Å) compared to the rest of V_1_H (3 to 4 Å) indicating a similar flexibility (fig. S7A).

The 21,495 WD40 bound particles were then subject to global 3D classification with 3 classes with a 6 Å filter resolution and using the input per-particle scale factor mode (fig. S2C). This identified that there were particles in all rotational states (Fig. 2A and table S3). Subsequent 3D classification of WD40 bound rotational state 2 particles allowed WD40-bound particles with and without mEAK-7 to be separated (Fig. 4A and table S7). Particles corresponding to each particle species were refined using NU refinement with per-particle scale factors turned on and particle subtraction and local refinement were carried out as above (Fig 2A, 4A).

V_1_H heterogeneity was initially investigated using 3D classification and 3D variability analysis (3DVA) of all 160,486 assembled V-ATPase particles and informed the refinement strategy (fig. S2B). Despite using 2-20 classes V_1_H generally seemed to segregate into two positions, referred to as V_1_H proximal conformation (V_1_H-P) and V_1_H distal conformation (V_1_H-D) (e.g. fig. S6C). Subsequently V_1_H heterogeneity was investigated for each consensus rotational state (figs. S6, D and E). 3D classification with 2 classes was used to separate out V_1_H-P and V_1_H-D for each consensus rotational state (fig. S6, D and E) and each WD40 bound rotational state (fig. S6, A and B). Subsequently, particle subtraction and local refinements and map combination were carried out as above (fig. S6 and tables S4 and S5). Consensus rotational state 1, 2 and 3 had 52.4%, 53.2%, 57.6% V_1_H-P and 47.6%, 46.8%, 42.4% V_1_H-D, respectively (figs S2, B, C and E; and S6, D and E; and table S4). ATG16L1-bound rotational states 1, 2 and 3 had 52.0%, 51.9%, 48.6% V_1_H-P and 48.0%, 48.1%, 51.4% V_1_H-D, respectively (figs. S2, C and E; S6, A and B; and table S5). The prevalence of V_1_H-P and V_1_H-D for V-ATPases with extra density was similar to the prevalence for the consensus rotational states. This suggests that V_1_H-P and V_1_H-D are not related to ATG16L1 binding and were likely non-specific flexible movements.

To create 2D projections (Fig. 1E) to compare CASM-induced V-ATPases with previous structures of uninduced V-ATPases ^29^ the composite WD40 bound rotational state 1 V-ATPase map and rotational state 1 uninduced V-ATPase map (EMD-21847) were imported to cryoSPARC. Both maps were low pass filtered to 8 angstrom resolution, the lowest resolution observed in the WD40 bound map. The uninduced map was aligned to the WD40-bound map using Align 3D maps. 2D projections were made by using the create templates job in cryoSPARC (Fig. 1E, *left*) or imaging maximum projections in ChimeraX v1.11 (Fig. 1E, *right*) ^69–71^ (thresholds were adjusted so the micelle had a similar density). Subsequently, images were subtracted in Fiji ^72^.

### Cryo-EM model building and refinement

To make the V_1_H-consensus model, an initial model was generated using AlphaFold3 consisting of V_1_H, V_1_E1, V_1_G1 and V_o_a1. The AlphaFold3 model was rigid body fit into the V_1_H consensus map (fig. S5A) in ChimeraX. The model was iteratively refined using ISOLDE ^44^ and ServalCat ^73,74^. Side chains were truncated to the α-carbon in regions where side chain density was not clear giving the final V_1_H-consensus model (PDB ID = 33YX).

The initial fit of the ATG16L1-WD40 model (PDB ID = 5NUV) in the V_1_H + WD40 map (fig. S8A) was achieved by masking the extra density peripheral to V_1_H and using the Fit in map command in ChimeraX. Subsequently all seven possible rotational fits of the WD40 model into the density were made by rotating the model in plane in ChimeraX. This gave 7 initial fits referred to as Fit 1 through Fit 7 (fig. S8B). To identify the correct fit cross-links ^1^ were mapped to each fit using XiView ^75^. The cross-link distances were exported and the mean cross-link distance was calculated. In tandem, 50 ns molecular dynamics (MD) simulations were carried out on fit 1 through 7; cross-correlation values were calculated for the WD40 domain within the map using comprehensive validation (cryo-EM) in Phenix (Fig. 2B, *center*) ^76,77^. See below for further details on MD simulations. Cross-linking, cross-correlation and MD simulations showed fit 4 was the best fit (Fig. 2B). Starting with the V_1_H-consensus model (PDB ID = 33YX) and an AlphaFold3 model of ATG16L1-WD40 domain residues 307-607 (PDB ID = 5NUV, contains mutations to stabilize the WD40 domain so was not used in the final model) were rigid body fit into the V_1_H + WD40 map (fig. S8A) in ChimeraX. The model was iteratively refined with Phenix real space refinement ^78^ and ISOLDE ^44^. During fitting of the ATG16L1-WD40 domain β-strand restraints were applied to maintain the structures of the blades of the WD40 domain. Side chains in the ATG16L1-WD40 domain model were then truncated to the α-carbon to give the final model (PDB ID = 34AJ).

Consensus rotational state models were built using the previously solved HEK293 V-ATPase structures ^29,41^ as a starting point (PDB IDs – 6WM2, 6WM3, 6WM4 and 7U4T). ADP and glycosylations were retained during refinement and all other ligands were removed; the models were iteratively refined using the sharpened composite map in ISOLDE ^44^ and the unsharpened composite map in ServalCat ^73,74^. Notably the rotational state 2 apo and mEAK-7 bound c-ring had to be rotated by one α-helix compared to previous structures ^29,41^. Subsequently, portions of the model corresponding to the V_1_H-consensus model were replaced with the V_1_H-consensus model using the Coot ^79,80^ replace fragment feature. Models were then refined with ISOLDE and ServalCat. Glycosylation’s were deleted. Side chains were then truncated to the α-carbon where side chain density was not clearly observed. This gave the final consensus models for State 1 (PDB ID = 34AN), State 2 Apo (PDB ID = 34EI), State 2 with mEAK-7 (PDB ID = 34EQ) and State 3 (PDB ID = 34DT).

To build ATG16L1-WD40 domain bound V-ATPase models, consensus V-ATPase models (PDB IDs 34A, 34EI, 34EQ and 34DT) were used as a starting point. The consensus models were rigid body fit in the rotational state with ATG16L1-WD40 domain density maps (Fig. 2A, 4A) using ChimeraX. Portions of the model corresponding to the V_1_H + WD40 model were replaced with the V_1_H + WD40 model using Coot. Subsequently the models were iteratively refined using ISOLDE and Coot giving the final ATG16L1-WD40 bound state 1 (PDB ID = 34AX), state 2 Apo (PDB ID = 34EV), state 2 with mEAK-7 (PDB ID = 34EX) and state 3 (PDB ID = 34EU) models.

Molecular dynamics simulations

To identify which rotation of the ATG16L1-WD40 domain was correct (fit 1 to 7 as above) each of the seven candidate structures (fig. S8B) was subjected to an identical simulation protocol: energy minimization, gradual heating to 300 K, equilibration under constant pressure, and 50 ns of production dynamics in explicit OPC water with the ff19SB force field (Amber 24) ^81,82^. The systems comprised approximately 350,000 atoms including the solvated complex with 150 mM NaCl.

Nine inter-protein crosslinks identified by DSS/BS3 XL-MS (score >= 50) ^1^ were applied as flat-bottom harmonic distance restraints on CA–CA atom pairs, with an upper bound of 30 Angstroms corresponding to the maximum expected crosslinker reach. These restraints penalize conformations in which crosslinked residue pairs exceed the physical reach of the crosslinker, thereby biasing each simulation toward experimentally consistent geometries. If a rotation is incorrect, the crosslinked residues will be positioned on incompatible faces of the propeller and the restraints will be persistently violated. Interface RMSD and cross-link satisfaction were used to assess fit quality. Interface RMSD: the root-mean-square deviation of V_1_H backbone atoms after alignment on WD40, quantified the magnitude of relative rigid-body displacement at the interface. A stable interface yields low RMSD; an unstable one shows progressive drift. Cross-link satisfaction: the fraction of trajectory frames in which all nine inter-protein cross-link distances were simultaneously below 30 Angstroms. This is a stringent criterion; a single violated cross-link disqualifies the frame. Each fit was subsequently ranked based on their Interface RMSD and cross-link satisfaction then ranks were summed and ordered to give a final rank.

To identify hot-spot residues Molecular Mechanics/Generalized Born Surface Area (MM/GBSA) alanine scanning was performed (fig. S10D). Calculations used igb=5 (GB-OBC2) with 150 mM salt, ff19SB force field, and 200 frames from the 100 ns production trajectory. Subsequently ΔΔG of the binding interface was calculated with mutations with a ΔΔG>2 being considered potential hotspot residues ^51–54^.

### WD40 domain pocket analysis

To identify stable druggable pockets on the ATG16L1-WD40 domain surface, the isolated WD40 domain (PDB ID = 5NUV, residues 307–607) was subjected to a 1 µs molecular dynamics simulation. The structure was prepared with tleap (AmberTools 24) ^82^ using the ff19SB protein force field ^81^ and OPC explicit water model ^83^. The system was solvated in a truncated octahedron box with a 12 Å solvent buffer, charge-neutralized with Cl⁻ ions, then supplemented with additional Na⁺ and Cl⁻ ions to achieve 150 mM NaCl. Hydrogen mass repartitioning (HMR) ^84^ was applied to the topology to permit a 4 fs integration timestep. Energy minimization was performed in two sequential stages: first with positional restraints on all non-hydrogen solute atoms (5,000 cycles; steepest descent for the first 2,500 cycles then conjugate gradient), then without restraints (5,000 cycles; steepest descent then conjugate gradient). The system was then heated from 0 to 300 K over 200 ps under NVT conditions with backbone positional restraints (5 kcal mol⁻¹ Å⁻², Langevin thermostat γ = 5 ps⁻¹). NPT equilibration was performed in two stages: 1 ns with backbone positional restraints (2 kcal mol⁻¹ Å⁻², γ = 2 ps⁻¹) then 2 ns without restraints (γ = 2 ps⁻¹, Berendsen barostat with pressure relaxation time τ_p = 2 ps, 1 atm). Production dynamics (1 µs, NPT, 300 K, 1 atm) were run using pmemd.cuda (Amber 24) with a Langevin thermostat (γ = 2 ps⁻¹), Berendsen barostat (τ_p = 2 ps), SHAKE constraints on all bonds to hydrogen, and a 10 Å non-bonded cutoff. Coordinates were saved every 25,000 steps (100 ps tper frame).

The production trajectory was processed with cpptraj (AmberTools 24) ^82,85^: solvent and ions were stripped, the trajectory was aligned on backbone heavy atoms (Cα, C, N, O) to the first production frame, and exported to DCD format. Pocket detection and per-frame volume tracking were performed using mdpocket (fpocket) ^86,87^, provided with the aligned DCD trajectory and the first production frame as reference structure. For each spatial grid point, the fraction of trajectory frames in which it was occupied by a detected pocket was computed; grid points occupied in ≥ 50% of frames were retained to define persistently sampled pocket regions. Grid points within 8 Å of the midpoint between the Cα atoms of F467 and K490 were extracted to define the pocket adjacent to these CASM-critical residues. Mean pocket volume was calculated from pocket volume estimates reported by mdpocket at each trajectory frame, averaged over frames in which a pocket was detected in the region of interest.

To further test fit 4 stability the equilibrated fit 4 structure was used as the starting point for a 200 ns production simulation. In addition to the original XL-MS restraints, a gentle distance bias was applied between V_1_H-Y36 and ATG16L1-K490: a flat-bottom harmonic restraint with no force below 15 Angstroms and a soft penalty (2.0 kcal/mol/Å^2^) above 15 Angstroms. This biasing strategy encourages conformational sampling in the vicinity of the K490 pocket without imposing a specific binding geometry, allowing the simulation to identify energetically favorable contact modes. In the molecular dynamics simulation, the V_1_H-Y36 loop engages the ATG16L1-K490 pocket.

### V-ATPase immunoprecipitation

For immunoprecipitation of V_1_H-FLAG tagged constructs, HEK293T cells were seeded in poly-L-lysine coated 15 cm dishes (two per condition). After 24 hours, cells were transfected with pcDNA3.1-ATP6V1H-FLAG construct using PEI. After a further 48 hours, cells were treated as indicated and lysed in ice-cold buffer containing 50 mM HEPES (pH 7.4), 150 mM NaCl, 1 mM TCEP, 1% w/v LMNG, 0.1% w/v CHS and fresh protease inhibitor cocktail (Sigma). Lysates were clarified by centrifugation at 16,200g for 25 min, 4 °C, and a small amount of sample was removed to store as input. Samples were then incubated with 50 μL of anti-FLAG M2 affinity gel (Sigma) at 4 °C, rotating, for 2 hours. After this, anti-FLAG gel was washed 5 times with 550 μL of buffer containing 50 mM HEPES (pH 7.4), 150 mM NaCl, 1 mM TCEP, 0.005% LMNG and 0.0005% CHS. Bound complexes were eluted by incubation with 500 µg/mL 3xFLAG peptide (Sigma) for 10 min at room temperature. Samples were analyzed by western blot.

### SDS-PAGE and western blot

Proteins were resolved on Mini-PROTEAN® TGX gels (Bio-Rad) and either stained with InstantBlue® Coomassie Protein Stain (Abcam) or transferred onto nitrocellulose membranes for western blotting.

Blots were first blocked with 5% dry milk powder in TBS with 0.1% Tween-20 for 30 min at room temperature. Primary antibodies were incubated with membranes for 1 hour at room temperature, or overnight at 4 °C. After incubation with species-specific IRdye 800CW and 680RD coupled secondary antibodies (LI-COR), membranes were scanned with an Odyssey CLx scanner (LI-COR).

### V_1_H and ATG16L1 point mutant screening

ATG16L1 and ATP6V1H knockout cell lines were generated in-house from a parental ATG13 KO GFP-LC3B HEK293 cell line (a kind gift from O. Florey). Cells were transfected with various pLenti-PGK-ATG16L1-FLAG-PuroR, pLenti-PGK-ATP6V1H-FLAG-PuroR or pLenti-PGK-mCherry-FLAG-PuroR constructs using polyethylenimine (PEI). Point-mutations in ATG16L1 and ATP6V1H constructs were generated by site-directed mutagenesis.

ATG16L1 and ATP6V1H knockout cell lines transiently reconstituted as above were treated with 100 µM monensin or vehicle for 1 hour. Cells were fixed using 4% formaldehyde for 20 minutes, washed, then incubated with Hoechst 33342 for 1 hour. High-content microscopy was carried out using a CellInsight CX7 LED High Content Screening Platform (Thermo Scientific). 30 images were acquired per well using a 20X lens. Image analysis and quantification of nuclei and GFP-LC3B spots were performed using built-in CX7 analysis software (Thermo Scientific).

### V-ATPase immunoprecipitation for liquid chromatography and tandem mass spectrometry

V-ATPase complexes were isolated as previously described ^1^. Briefly, A549 cells were cultured for 72 hours in three 15 cm dishes per condition. Cells were treated with 10 µM monensin or vehicle 1 hour before harvesting. Cells were harvested by scraping in ice-cold PBS. Cell pellets were frozen in liquid nitrogen and stored at -70 °C until V-ATPase immunoprecipitation.

Frozen cell pellets were lysed in ice-cold buffer containing 50 mM HEPES (pH 7.4), 150 mM NaCl, 1 mM TCEP, 1% w/v lauryl maltose neopentyl glycol (LMNG; Anatrace), 0.1% w/v cholesteryl hemisuccinate (CHS; Anatrace), protease inhibitor cocktail (Sigma) and PhosStop phosphatase inhibitor cocktail (Roche). Lysates were incubated for 40 minutes at 4°C, rotating, then clarified by centrifugation at 16 000 *g* for 30 minutes. Cleared lysates were incubated with 3 μg SidK(1-278)-3xFLAG for 1 hour 30 minutes at 4 °C, rotating. 20 µl anti-FLAG M2 affinity gel (Sigma) was then added and incubated for a further 2 hours. The resin was washed 5 times with 500 μl buffer containing 50 mM HEPES (pH 7.4), 150 mM NaCl, 1 mM TCEP, 0.005% w/v LMNG (Anatrace) and 0.0005% w/v CHS (Anatrace). V-ATPase complexes were eluted with 2.5 column volumes 500 μg/ml 3xFLAG peptide (Sigma).

### Liquid chromatography and tandem mass spectrometry

V-ATPase samples were prepared for proteomic analysis using S-Trap micro columns (Protifi) according to manufacturer’s protocol, and digested overnight with trypsin at 37°C. The resulting peptides were analyzed in collaboration with the Crick Proteomics Science Technology Platform using a hybrid quadrupole orbitrap mass spectrometer (Orbitrap Eclipse, Thermo Scientific) in data-dependent acquisition mode. Raw files were processed using MaxQuant v2.6.5.0 ^88^. Peptides were searched against the UniProt KB with the Andromeda search engine ^89^, using search specificity Trypsin/P and allowing up to two missed cleavages. Carbamidomethylation of cysteines was set as a fixed modification with oxidized methionine, protein N-acetylation, serine, threonine or tyrosine phosphorylation, and lysine or arginine methylation considered as variable modifications. The false discovery rate at both peptide and protein level was fixed at 1%. For each protein group the label-free quantification (LFQ) value, a measure of protein abundance, was used in downstream analyses ^90^.

Further analysis was carried out in Perseus v2.0.11 ^91^. Proteins mapped to known contaminants or detected in fewer than two samples were removed before analysis. Missing values were imputed from a normal distribution with parameters width = 0.3 and downshift = 1.8. Statistical analysis and data visualization was carried out in R version 4.5.2 ^92^.

### TFE3 relocalization analysis

HEK293 ATG13/V_1_H double knockout cells were transduced with lentiviruses encoding either V_1_H WT or V_1_H Y36A expression constructs (pLenti-PGK-ATP6V1H(WT)-FLAG-PuroR and pLenti-PGK-ATP6V1H(Y36A)-FLAG-PuroR respectively) by spinoculation. Cells were seeded at a density of 2.5 × 10^5^ cells per well in 12-well plates in DMEM (Sigma Aldrich, D6546-500mL) supplemented with 10% fetal calf serum (FCS) 24 hours prior to transduction. For each condition, 250 μL of lentiviral supernatant was mixed with 250 μL of complete growth medium supplemented with 8 μg/mL polybrene. For the non-transduced control, lentiviral supernatant was replaced with an equal volume of complete medium. A total of 500 μL of transduction mixture was added to each well, and plates were centrifuged at 500 × g for 60 min at room temperature before incubation overnight at 37°C. The following day, the transduction medium was replaced with fresh complete medium. Transduced cells were subsequently split into 6-well plates and placed under selection with 4 μg/mL puromycin until all non-transduced control cells were eliminated and stable transduced populations had expanded. Following antibiotic selection, cells were maintained under standard culture conditions and subsequently characterized by immunofluorescence microscopy and western blot-based LC3B lipidation assays.

Cells were seeded onto glass coverslips (13 mm diameter, No. 1.5H high-precision coverslips, Marienfeld) coated with fibronectin (Sigma Aldrich F1141, 1 mg/ml) at a density of approximately 1.5 × 10^5^ cells/mL. After 72 hours, cells were treated with 10 μM monensin for 1 hour prior to fixation with 4% formaldehyde for 15 min at RT. For TFE3 staining, cells were washed twice with PBS, permeabilized with 0.1% Triton X-100 in PBS for 3 min, and blocked in 3% BSA in PBS for 30 min. Cells were incubated with primary antibody rabbit anti-TFE3 (Abcam, ab179804) diluted 1:200 in 3% BSA (Sigma Aldrich A2153-100G) for 1 hour at RT. After three PBS washes, cells were incubated for 1 hour with Alexa Fluor 647-conjugated goat anti-rabbit IgG (H+L)(Thermo Fischer, A32733TR)(1:500) and Hoechst 33342 (1:2000) diluted in 3% BSA. Coverslips were washed twice with PBS and were mounted using mounting solution.

Images were acquired using Olympus iSIM confocal using 405 nm, 488 nm, and 641 nm laser lines for nuclei, GFP-LC3B, and TFE3 detection, respectively. A Z-series of optical sections were captured at 0.2 μM increments. Image analysis was performed using a custom Fiji/ImageJ macro. To quantify TFE3 integrated intensity per nucleus, nuclei were segmented from the DAPI channel following standardized thresholding and converted into regions of interest (ROIs). Nuclear ROIs were overlaid onto the corresponding TFE3 fluorescence images, and mean fluorescence intensity, integrated density, and nuclear area were measured for each nucleus. Nuclear TFE3 intensity was calculated as integrated density normalized to nuclear area. Segmentation masks were saved for quality control, and measurements from all nuclei across all images were exported for downstream statistical analysis. P values are stated; Kruskal-Wallis test with Dunn’s multiple comparisons test. Approximately 400 cells were analyzed per genotype and treatment condition.

## Supplementary Materials

**Fig. S1.**
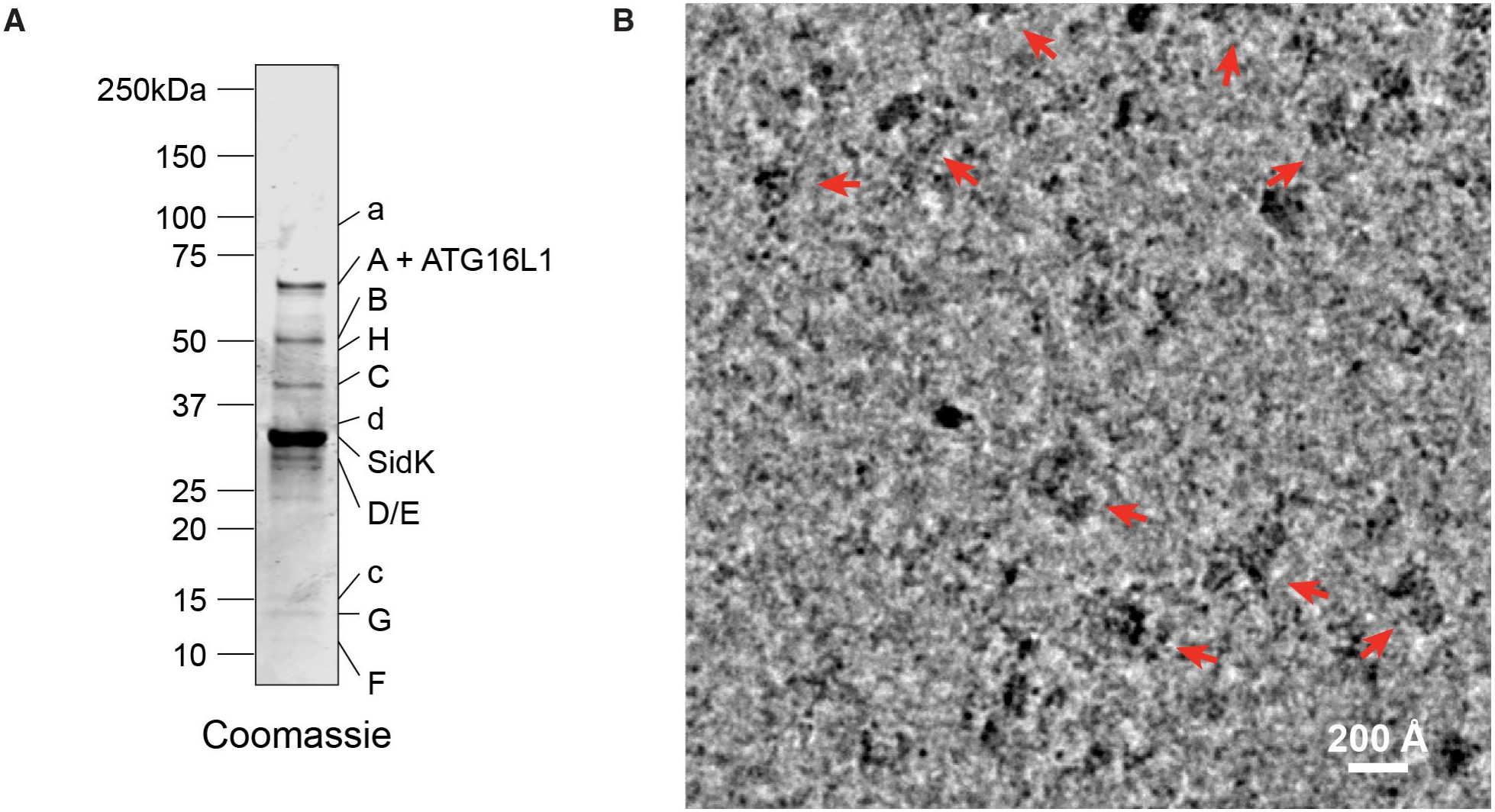
Purification of CASM-induced V-ATPases. (**A**) CASM-induced V-ATPases analyzed by SDS-PAGE and visualized with Coomassie stain. (**B**) Section of a 20 Å low-pass filtered cryo-EM image of CASM-induced V-ATPases. Red arrows indicate example V-ATPase complexes.

**Fig. S2.**
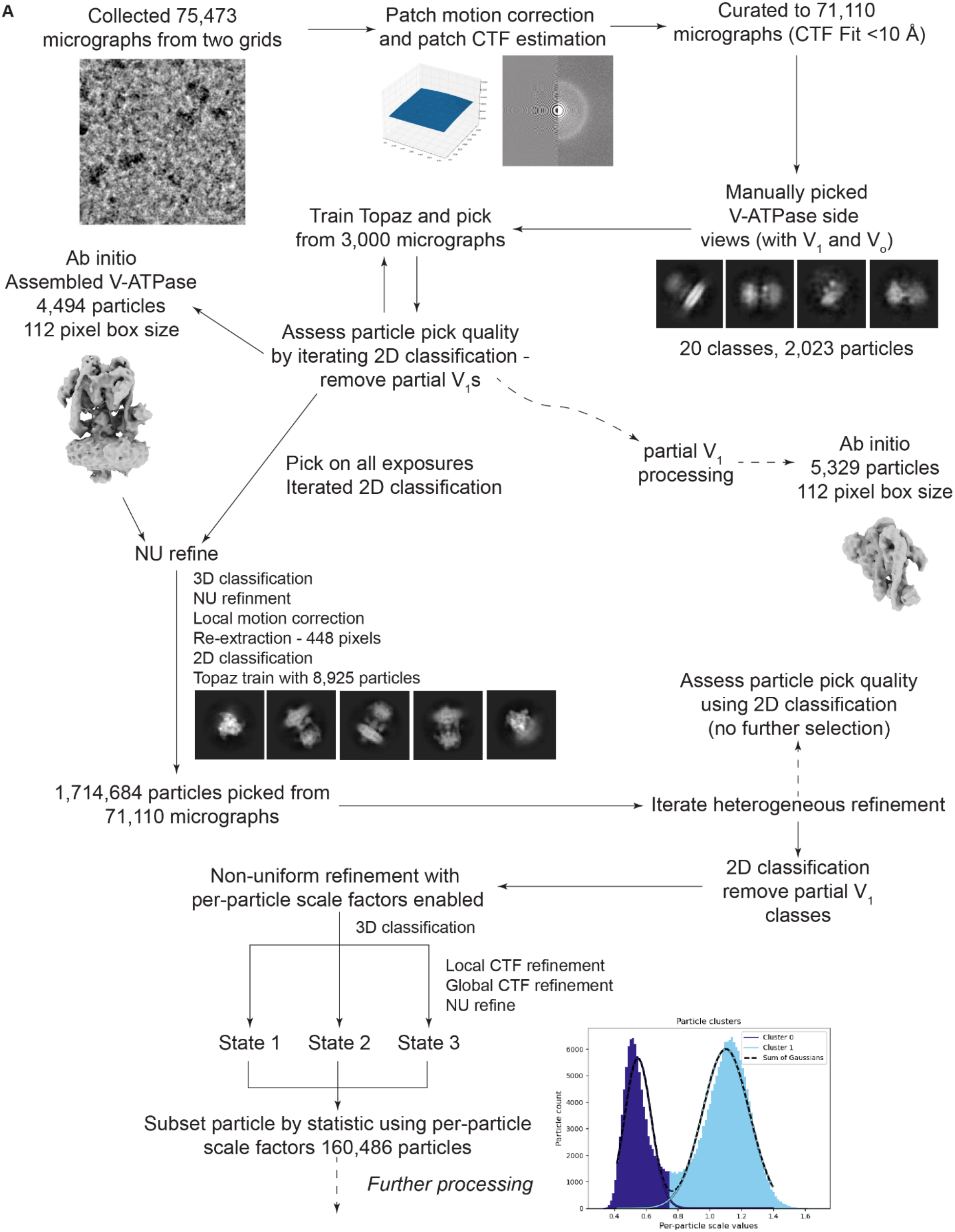
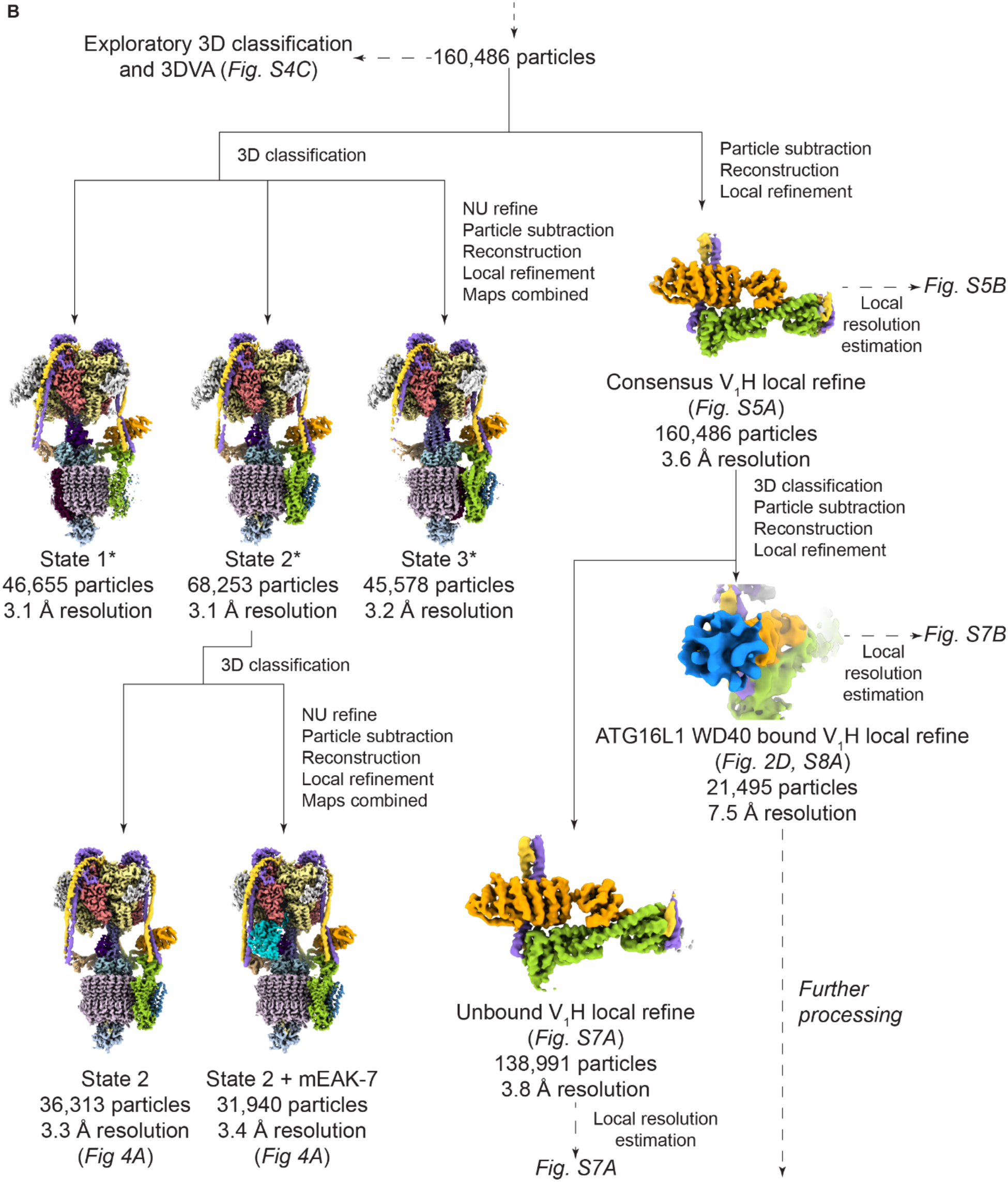
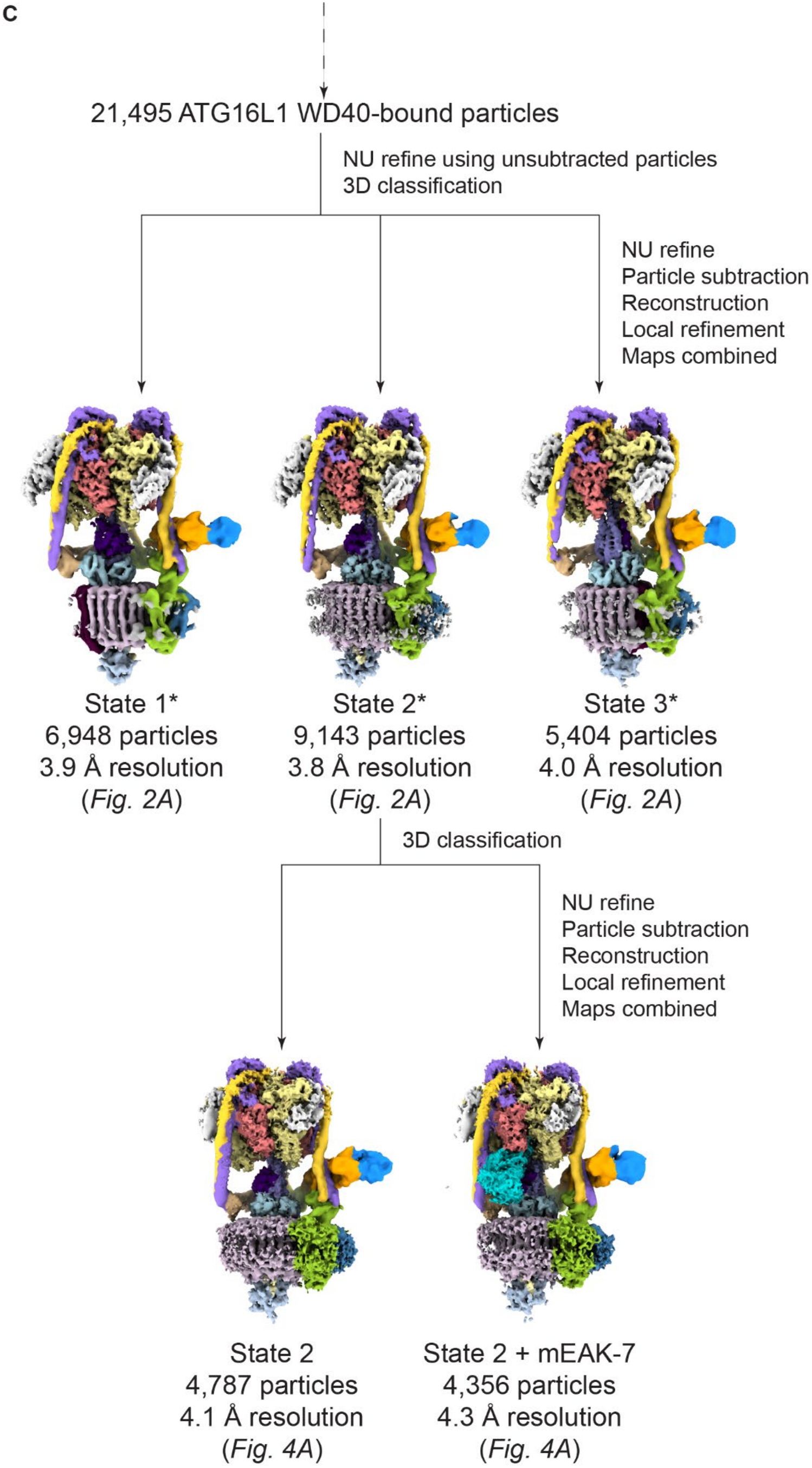
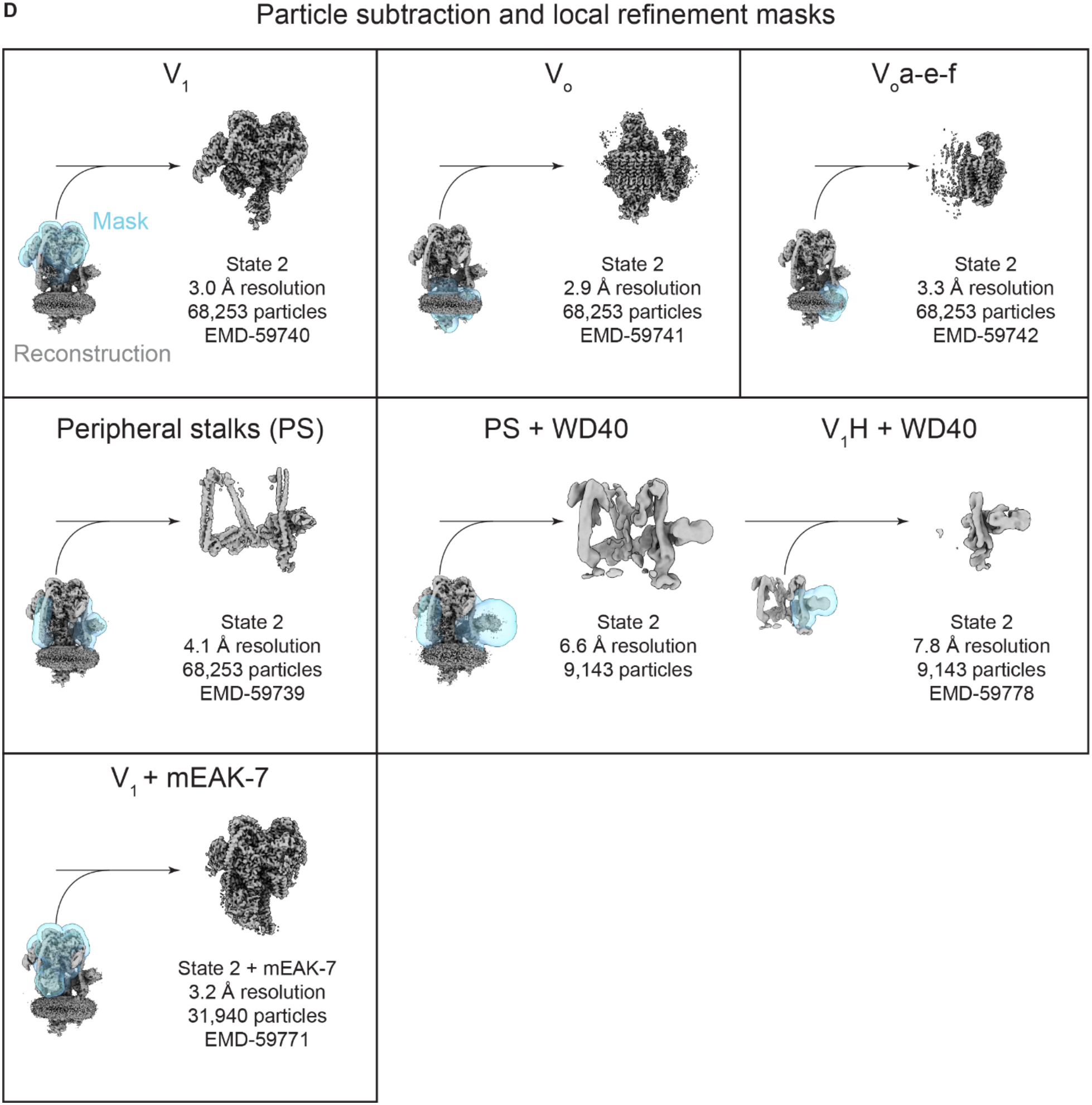
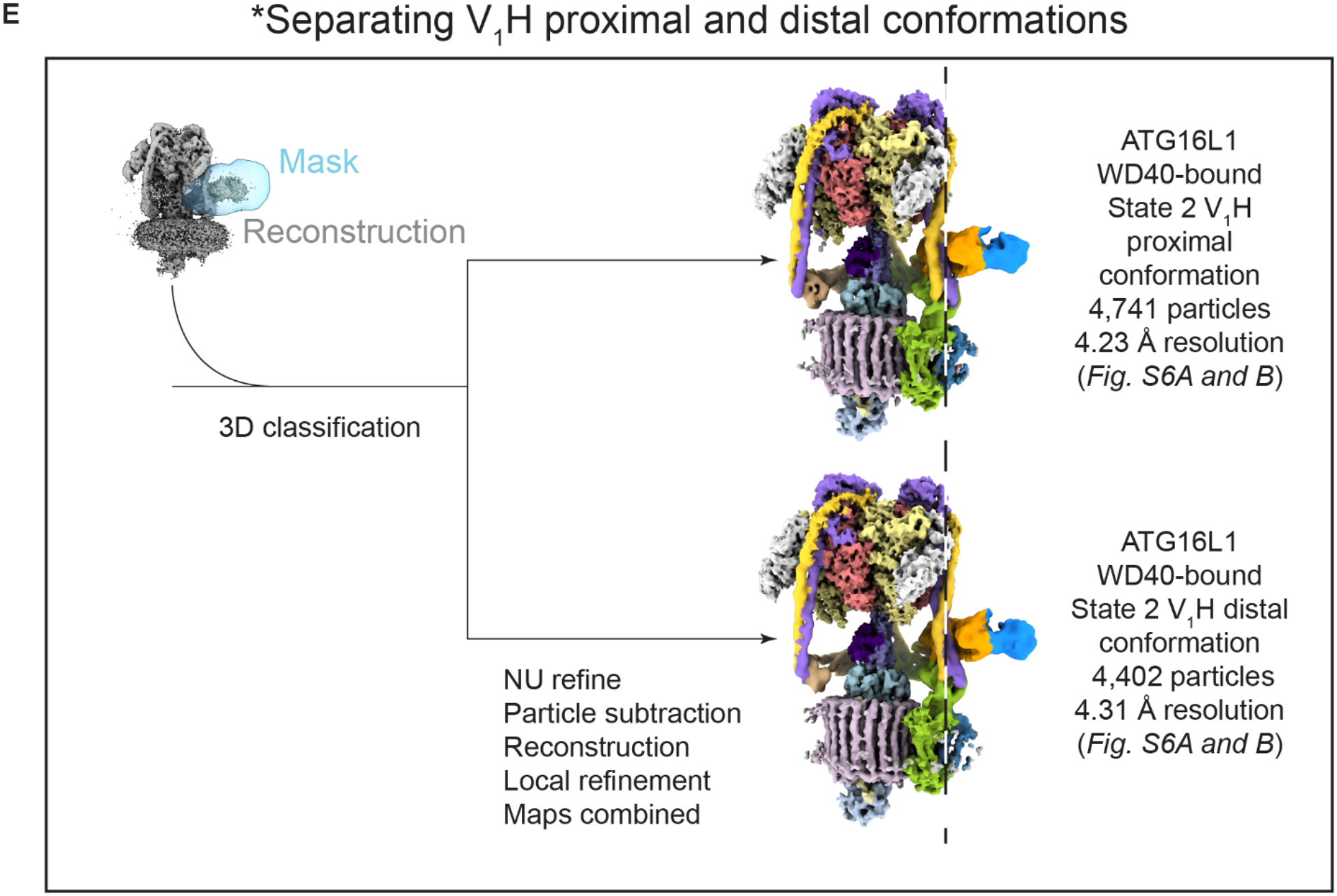
Cryo-EM image analysis workflow. (**A**) Initial particle picking and cleaning strategy. (**B**) Processing for separating out rotational states and mEAK-7 bound particles as well as strategy for separating out ATG16L1-WD40 bound particles. (**C**) Strategy for assessing rotational state composition of ATG16L1-WD40 bound particles and mEAK-7 binding. (**D**) Particle subtraction and local refinement strategies focusing on V_1_, V_o_, V_o_a-e-f, peripheral stalks, PS+WD40, V_1_H + WD40 and V_1_ + mEAK-7. Light blue transparent density shows the mask used for particle subtraction and local refinement. Density outside the mask was subtracted and density within the mask was locally refined. (**E**) Reconstructions marked with an * in B) and C) had their corresponding consensus NU refine (globally aligned) map processed via the separating V_1_H proximal and distal conformations workflow. The transparent light blue density corresponds to the mask used during 3D classification. Further particle subtraction and local refinement was carried out as in D).

**Fig. S3.**
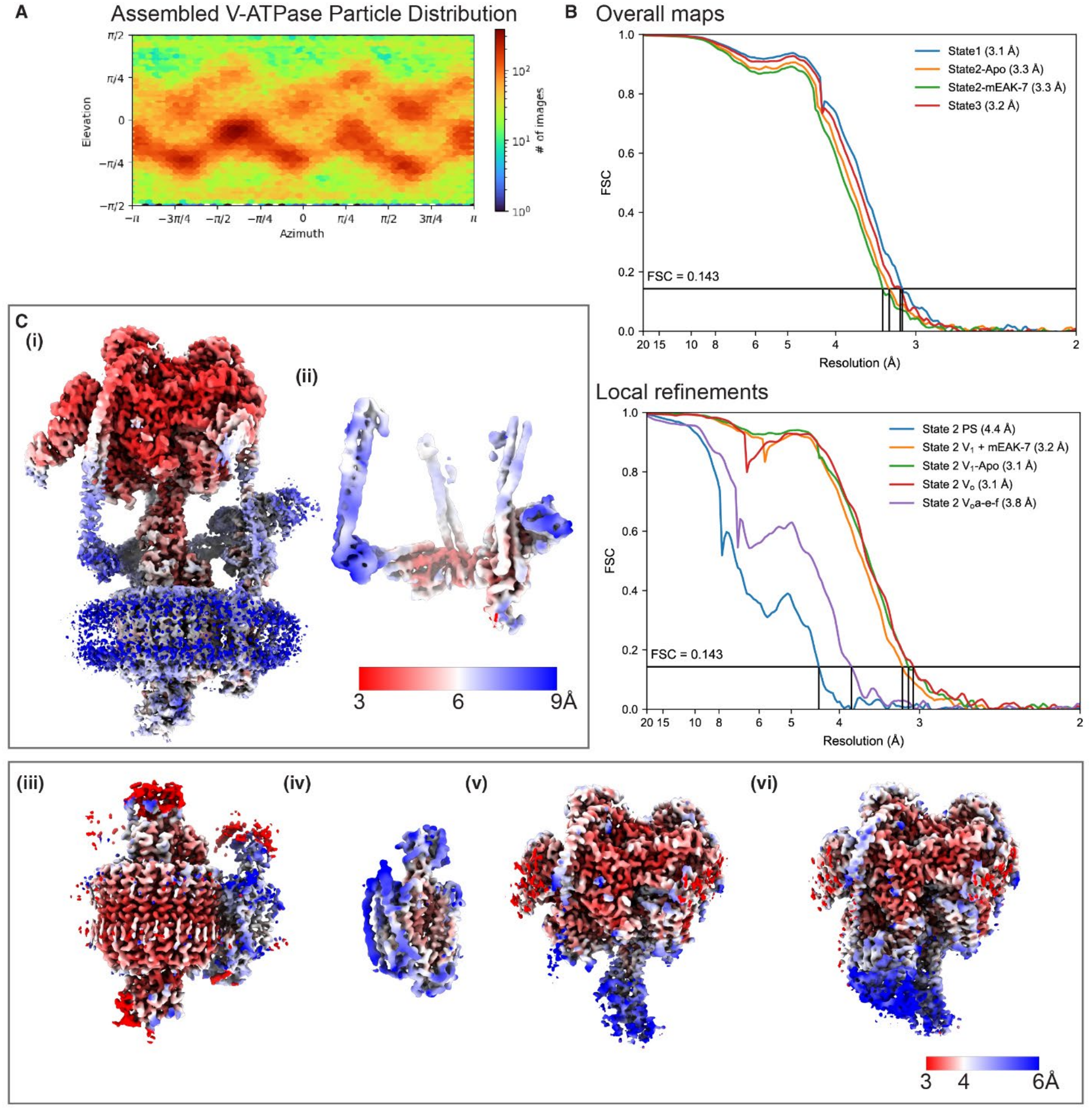
Cryo-EM map validation of assembled V-ATPases. (**A**) Particle orientation distribution for all 160,486 assembled V-ATPase particles. (**B**) Fourier shell correlation (FSC) curves ^93^ following gold standard refinement with correction for the effects of mask for maps of rotational states 1, 2, 2 + mEAK-7 and 3 (*top*), and local refinements of State 2 peripheral stalks (PS), V_1_ + mEAK-7, V_1_, V_o_ and V_o_a-e-f (*bottom*). (**C**) Local resolution measurement for (i) the overall map of rotational state 2, the locally refined rotational state 2 (ii) PS, (iii) V_o_, (iv) V_o_a-e-f, (v) V_1_, (vi) V_1_ + mEAK-7.

**Fig. S4.**
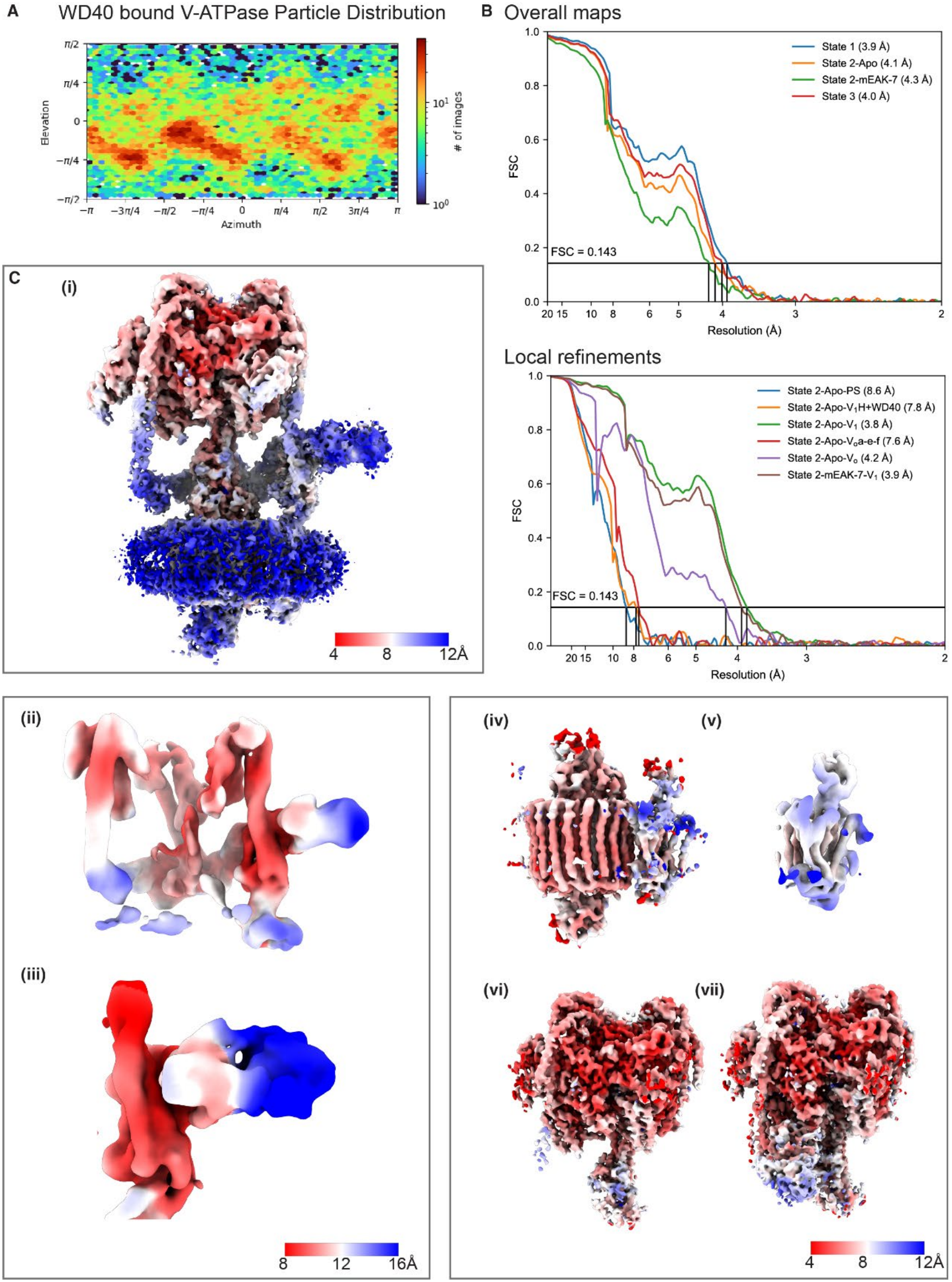
Cryo-EM map validation of ATG16L1-WD40-bound assembled V-ATPases. (**A**) Particle orientation distribution for all 21,495 ATG16L1-WD40 bound assembled V-ATPase particles. (**B**) Fourier shell correlation (FSC) curves following gold standard refinement with correction for the effects of mask for maps of ATG16L1-WD40 bound rotational states 1, 2, 2 + mEAK-7 and 3 (*top*), and local refinements of state 2 peripheral stalks (PS), V_1_ + mEAK-7, V_1_, V_o_ and V_o_a-e-f (*bottom*). (**C**) Local resolution measurement for (i) the overall map of ATG16L1-WD40 bound rotational state 2, the locally refined ATG16L1-WD40-bound rotational state 2 (ii) PS + WD40, (iii) V_1_H + WD40, (iv) V_o_, (v) V_o_a-e-f, (vi) V_1_, (vii) V_1_ + mEAK-7.

**Fig. S5.**
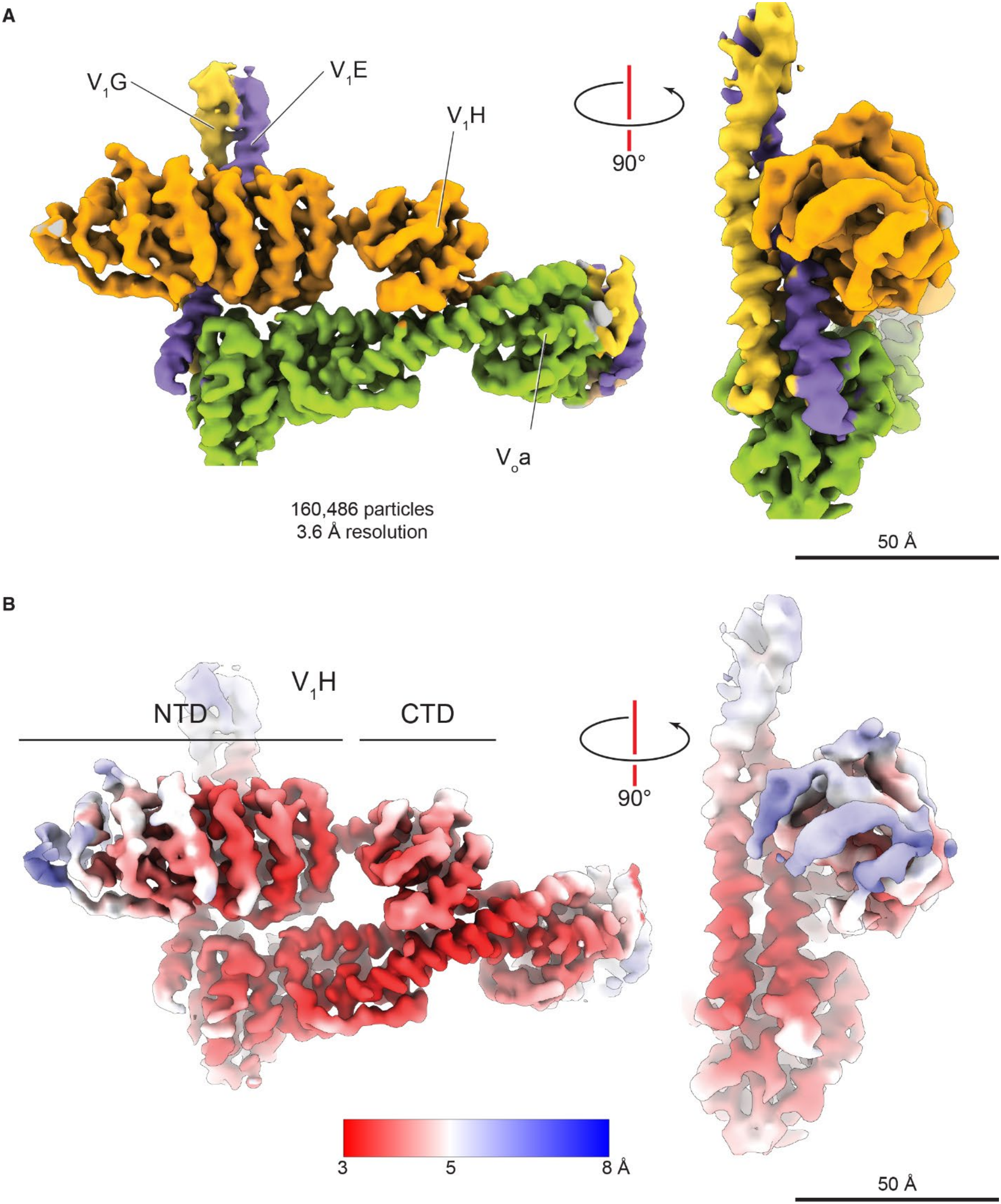
V_1_H residues 17-120 are flexible. (**A**) Locally refined V_1_H and neighboring V_1_E, V_1_G and V_o_a1 subunits after particle subtraction for all 160,486-consensus assembled V-ATPases (fig. S2B). Resolution was determined using a gold-standard Fourier shell correlation (FSC). (**B**) Local resolution estimation of A) at FSC=0.5.

**Fig. S6.**
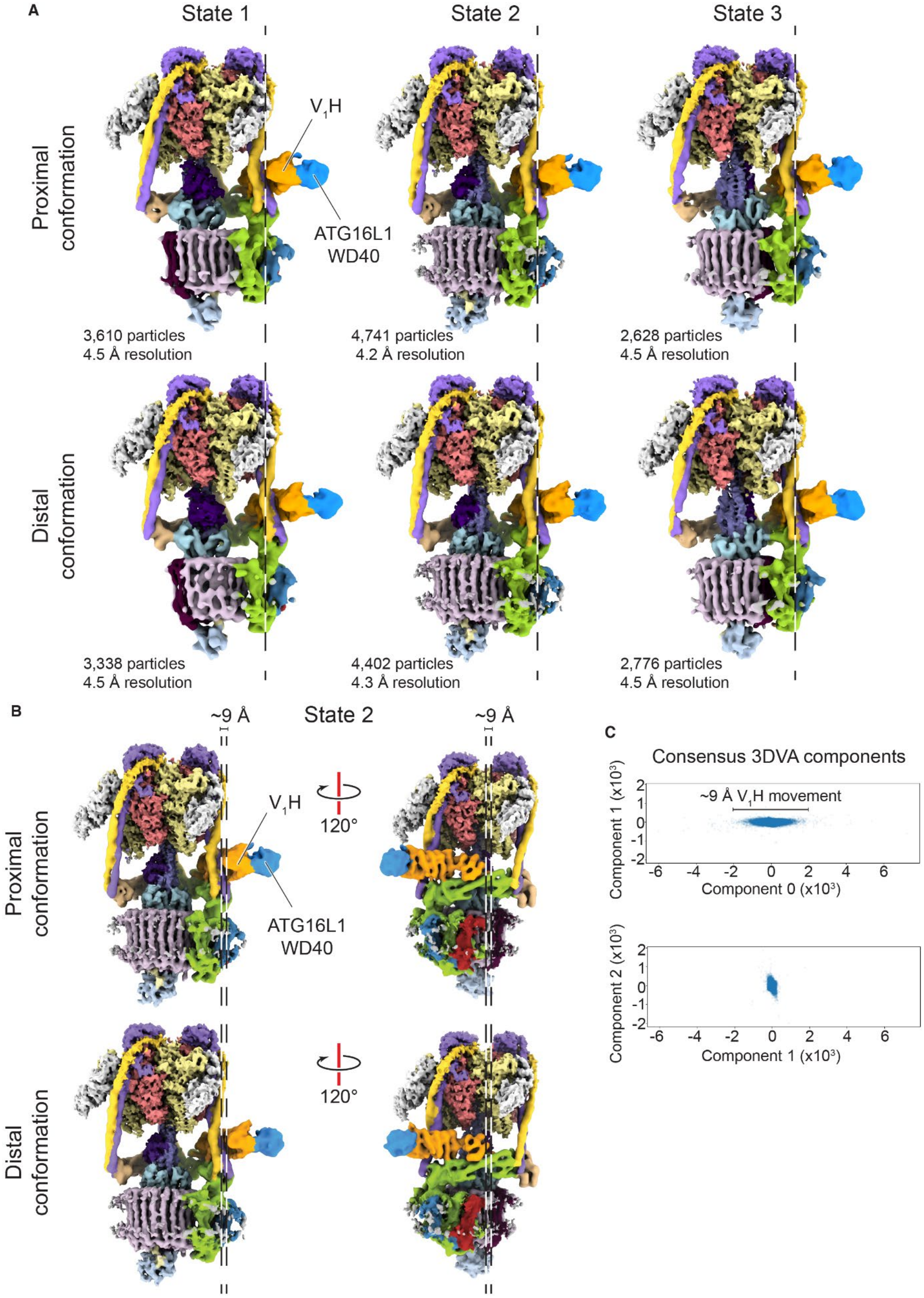
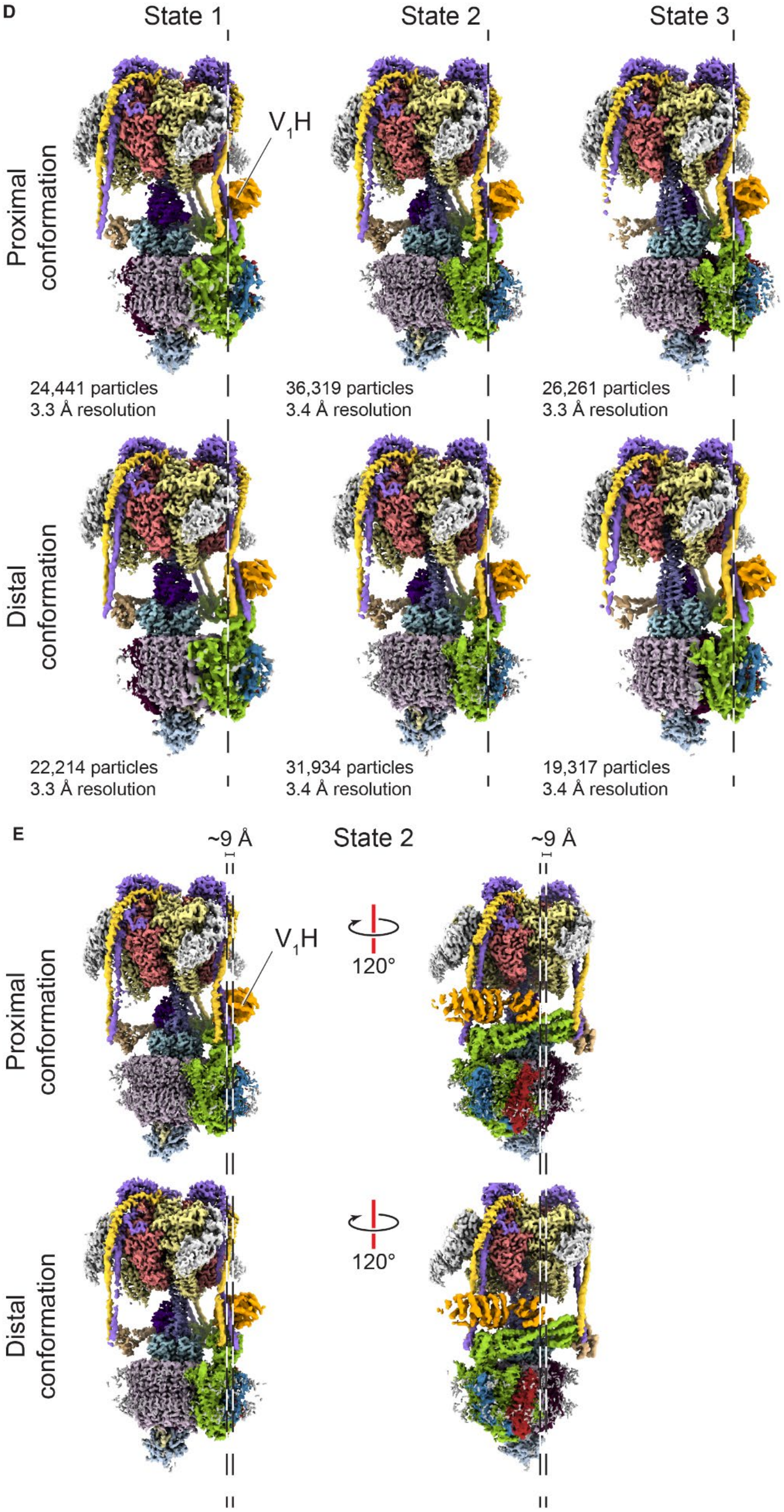
The V_1_H subunit remains mobile in both the ATG16L1-bound and unbound conformations. (**A**) Reconstructions of different V_1_H proximal and distal conformations for each ATG16L1-WD40-bound rotational state. An alternating black and white line highlights V_1_H movement. (**B**) Rotational state 2 V_1_H proximal and distal conformations highlighting the ∼9 Å V_1_H movement in the x and z planes with alternating white and black lines. (**C**) 3DVA components calculated from the consensus V-ATPase map and particles with the component which largely corresponds with V_1_H movement labelled. (**D**) Reconstructions of different V_1_H proximal and distal conformations for each consensus rotational state. (**E**) Rotational state 2 V_1_H proximal and distal conformations highlighting the ∼9 Å V_1_H movement in the x and z planes with alternating white and black lines.

**Fig. S7.**
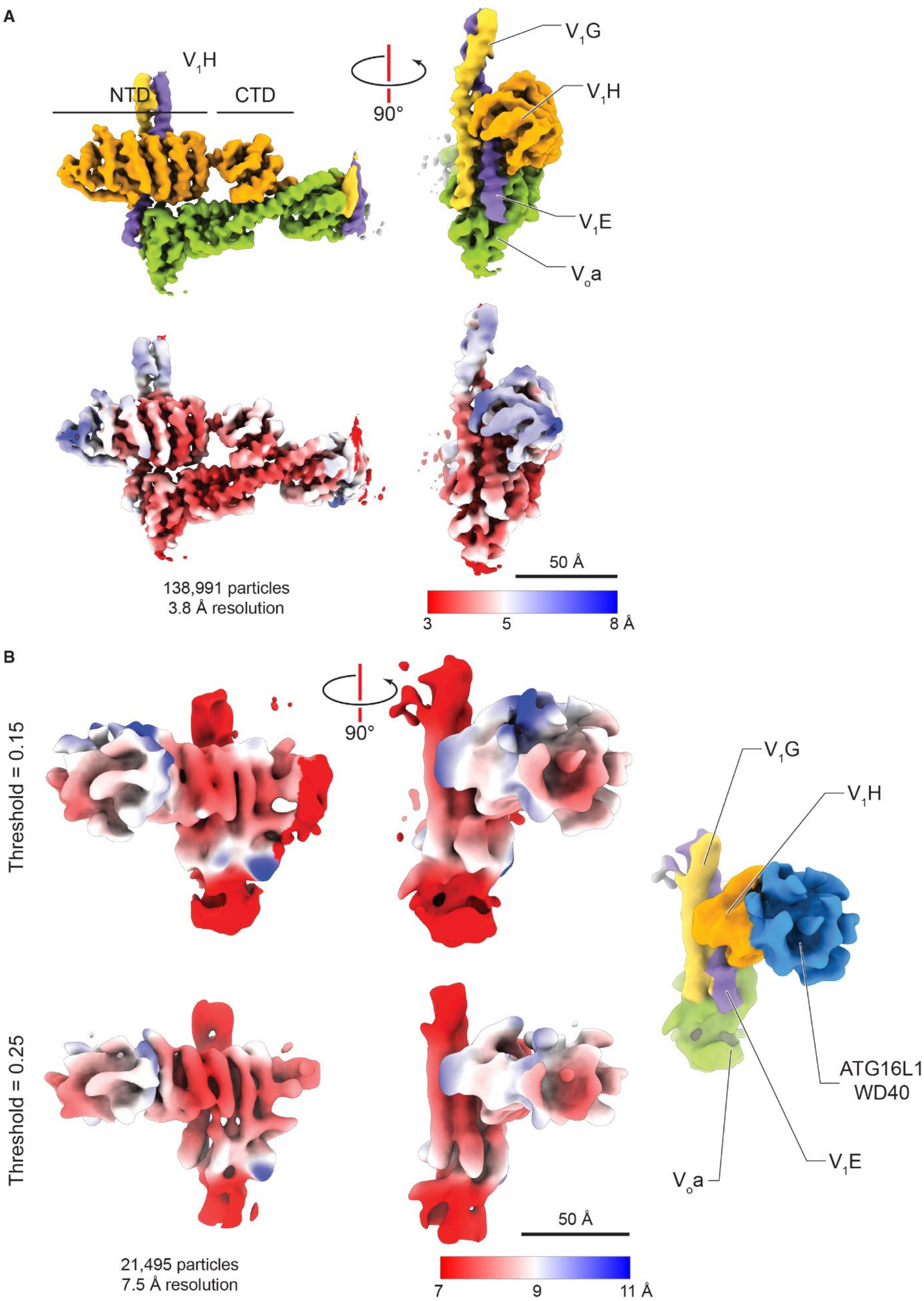
V_1_H residues 17-120 are flexible when ATG16L1-WD40-bound and unbound. (**A**) Local refinement of V_1_H and neighboring V_1_E, V_1_G and V_o_a1 subunits after particle subtraction of 138,991 assembled V-ATPase particles colored by polypeptide identity (*top*). Local resolution measurement of V_1_H and neighboring subunits (*bottom*). (**B**) Local resolution measurement of V_1_H bound to the ATG16L1-WD40 domain and neighboring V_1_E, V_1_G and V_o_a1 subunits after particle subtraction and local refinement of 21,495 assembled V-ATPase particles. Resolutions were determined using gold-standard Fourier shell correlation.

**Fig. S8.**
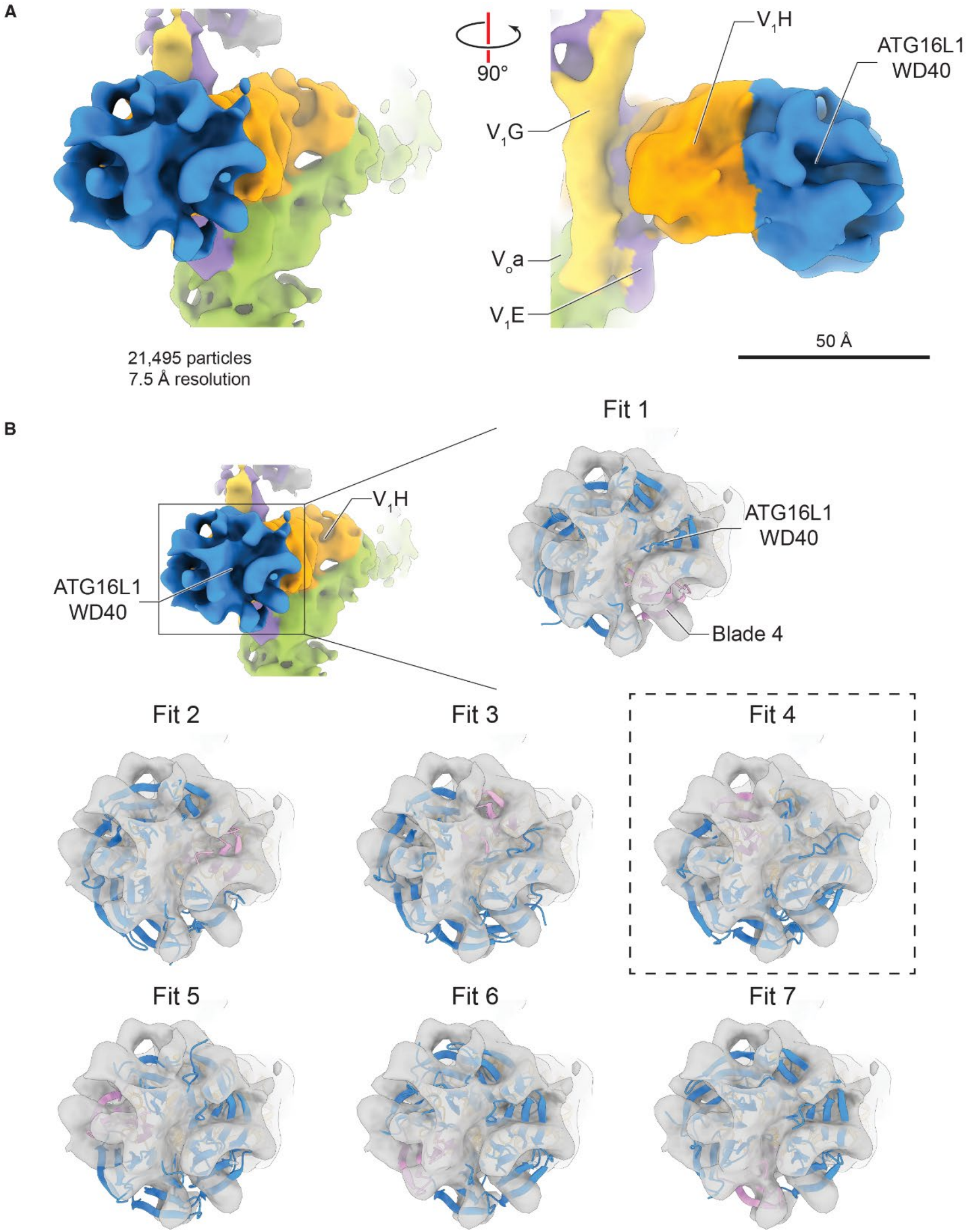
Maps and model building strategy of V_1_H-NTD/ATG16L1-WD40-domain interaction. (**A**) Particle subtraction and local refinement of the 21,495 particles with extra density near V_1_H. (**B**) Initial fits of the *H. sapiens* ATG16L1-WD40 domain crystal structure (PDB ID = 5NUV) into the extra density near V_1_H. The best initial fit, fit 4, is enclosed with a dashed box.

**Fig. S9.**
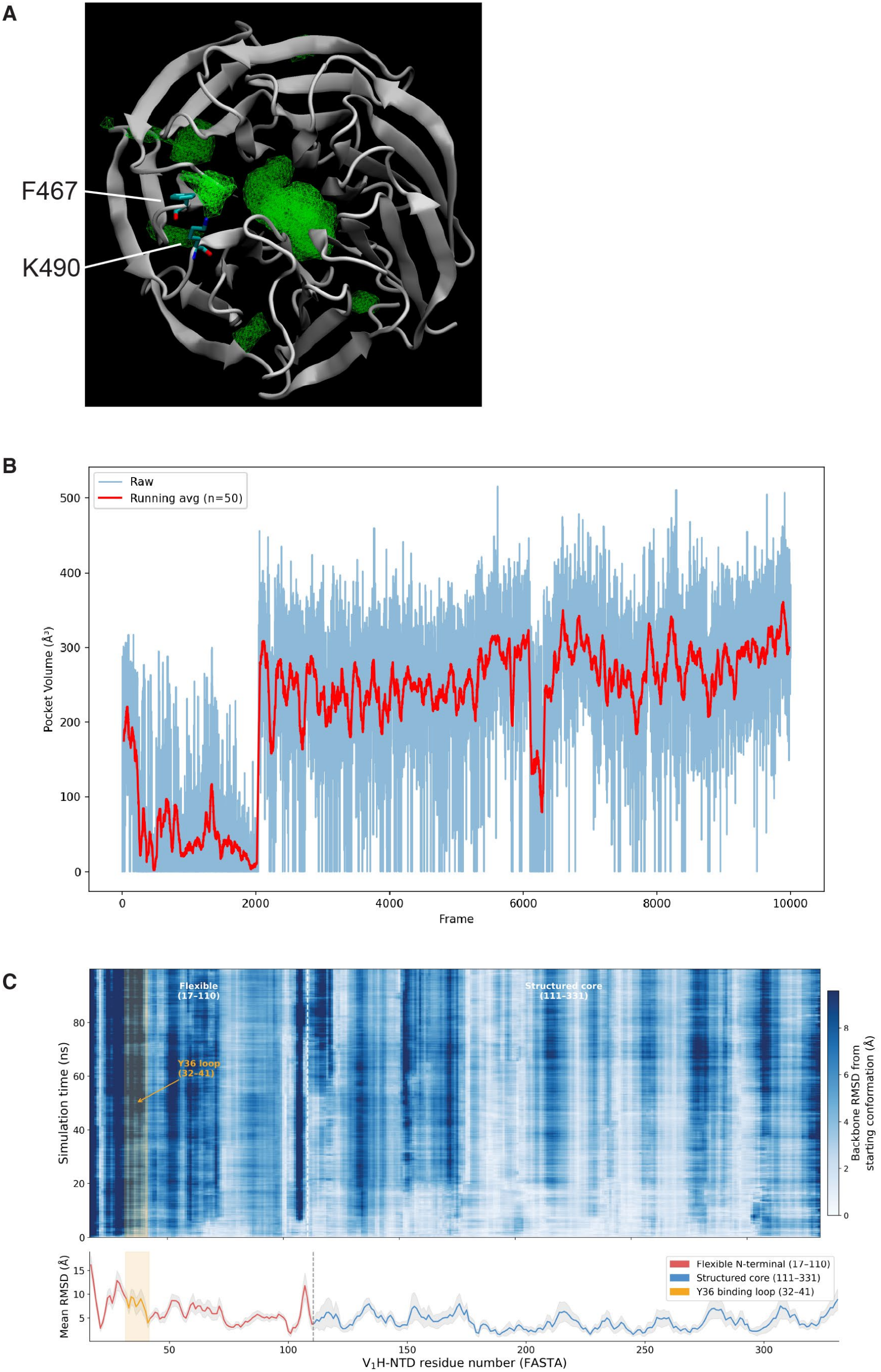
Molecular dynamics reveals an expandable binding pocket near K490 and F467 as well as the backbone flexibility of residues 32-44 in V_1_H. (**A**) Pocket detection based on a 1 μs molecular dynamics simulation of the ATG16L1-WD40 domain (PDB ID = 5NUV). Identified pockets are presented as a green mesh. (**B**) Average pocket volume plotted over time during simulation in A). (**C**) Backbone α-carbon RMSD from a 100 ns MD simulation of V_1_H interacting with the ATG16L1-WD40 domain, corrected for internal motion only.

**Fig. S10.**
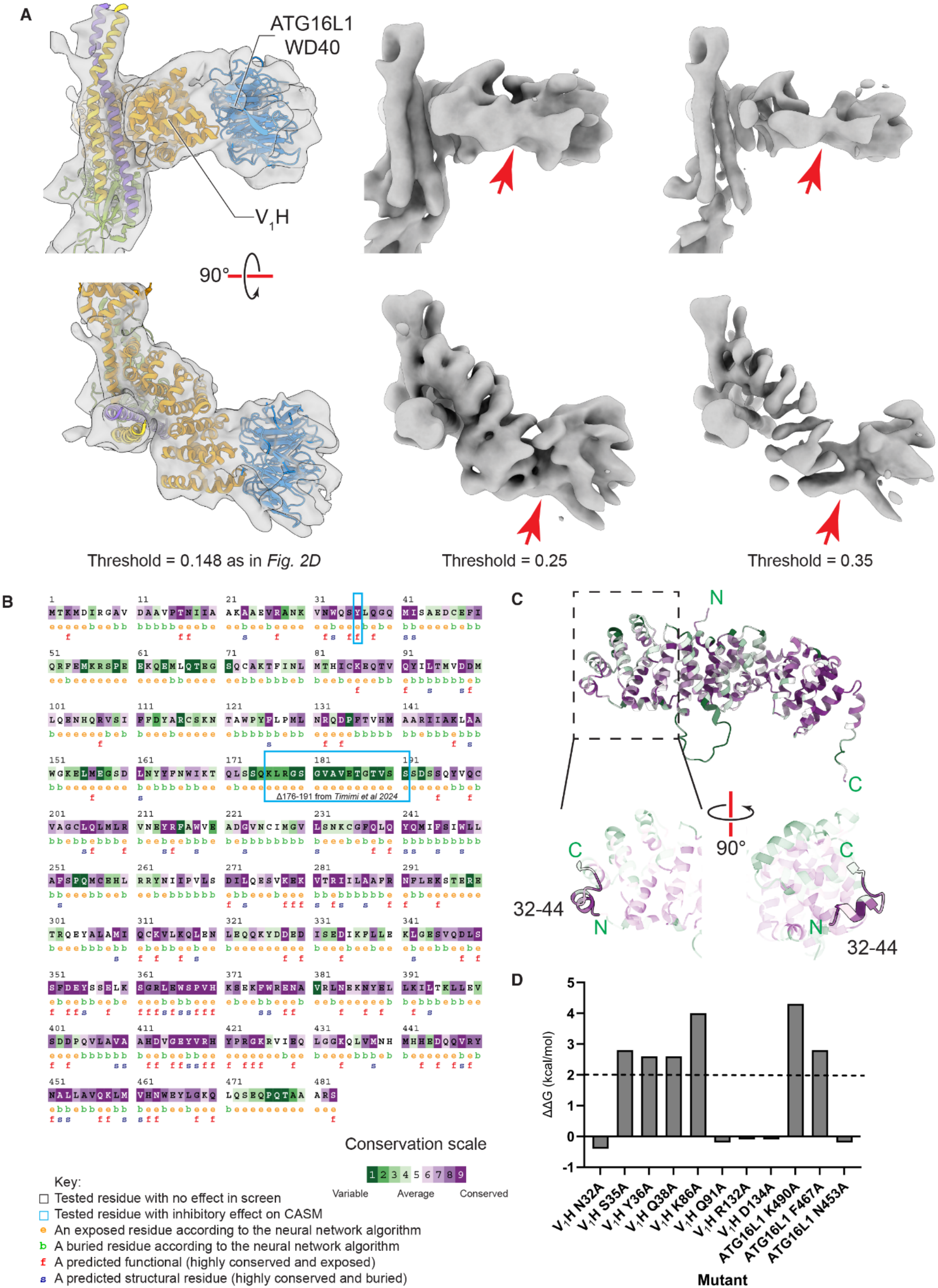
Identifying important V_1_H residues in the V_1_H/ATG16L1-WD40 domain interaction. (**A**) Reconstructions of the V_1_H-NTD and ATG16L1-WD40 domain interaction at different thresholds. Red arrow points towards the strongest density between the V_1_H-NTD and ATG16L1-WD40 domain, which corresponds to V_1_H residues 32-44, 79-89 and ATG16L1-WD40 residues 410,467,469,490,536,537. (**B**) Conservation analysis of V_1_H using ConSurf. (**C**) Conservation mapped to a model of V_1_H with N and C-terminal residues labelled (*top*). Residues 32-44 are highlighted with a black outline with residue 32 labelled N and residue 44 labelled C (*bottom*). (**D**) Molecular dynamics mutation to alanine screen using our initial fit 4 (fig. S8B) as a starting model.

**Fig. S11.**
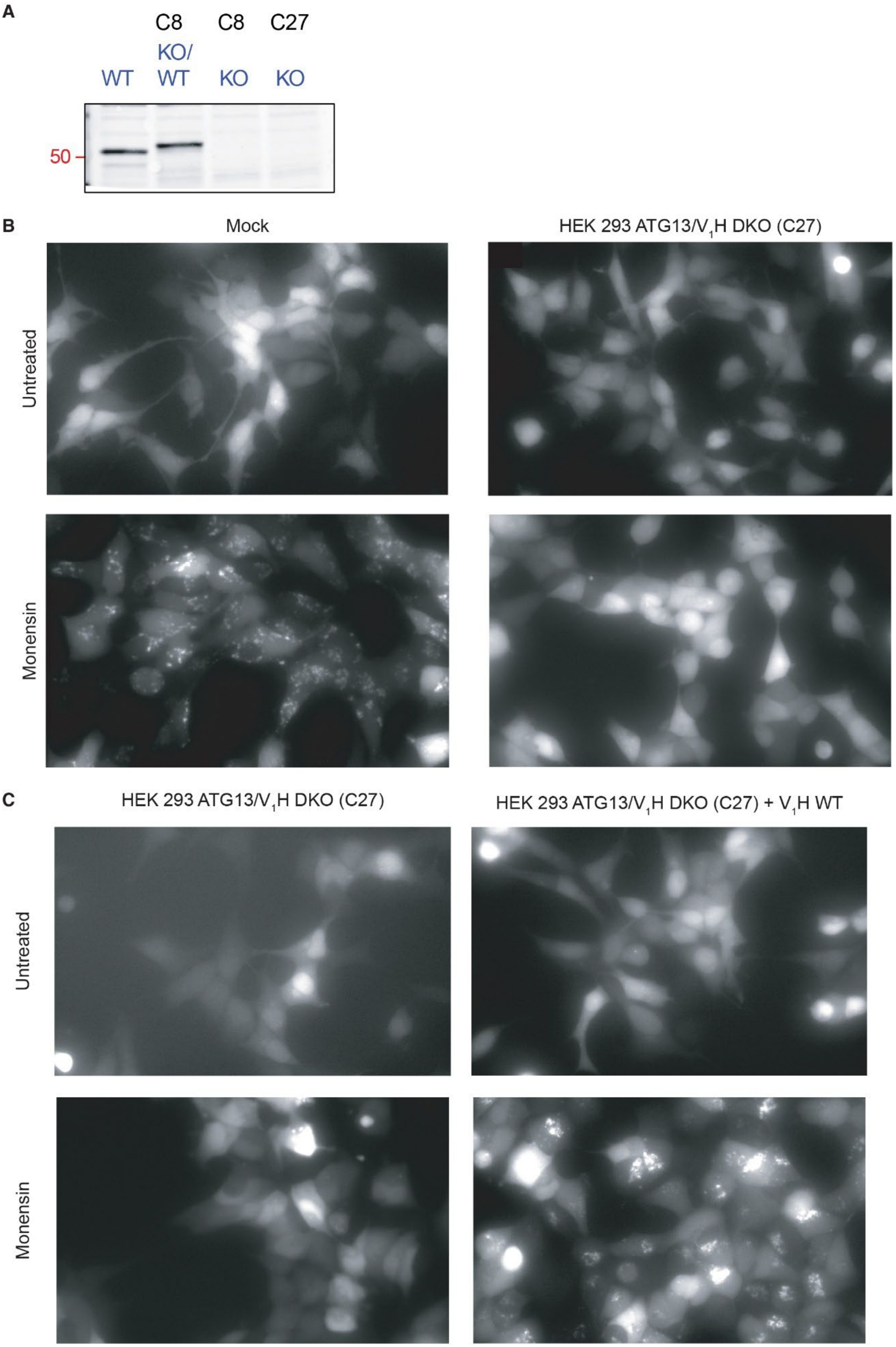
Making a HEK ATG13/V_1_H DKO cell line. (**A**) Western blot. Inference of CRISPR Edits (ICE) Knockout Analysis. Fluorescence microscopy images of LC3B-GFP: (**B**) LC3B lipidation assays of cell line to check V_1_H KO corresponds with reduced LC3B lipidation. (**C**) Reconstitution experiments to validate that addition of V_1_H back into cells restores phenotype.

**Fig. S12.**
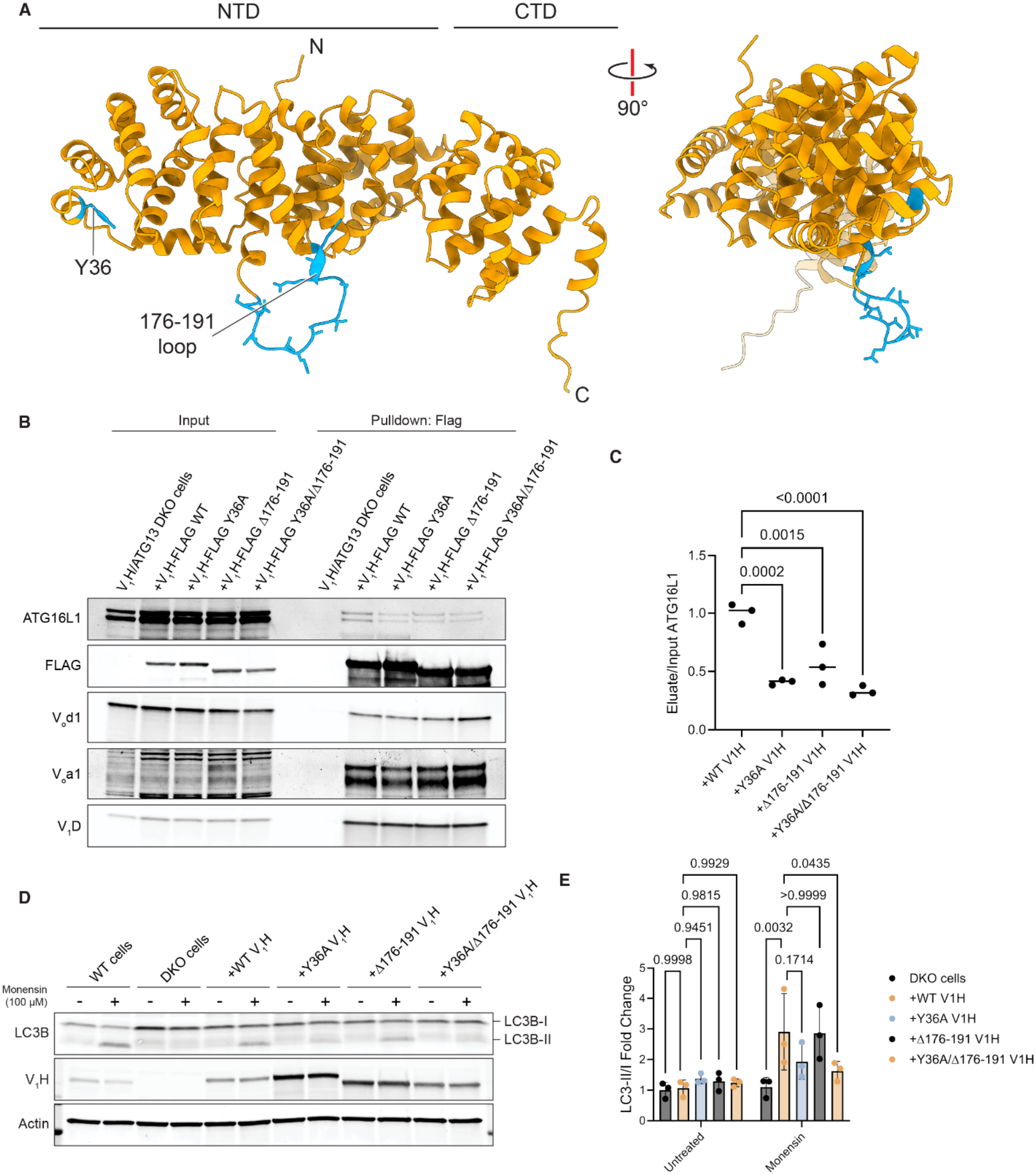
Making a Δ176-191/Y36A V_1_H mutant. (**A**) Y36 and 176-191 loop mapped to model of V_1_H generated by ConSurf. (**B**) Immunoprecipitation of WT, Y36A, Y36A/Δ176-191 V_1_H-FLAG constructs from ATG13/V_1_H DKO HEK293 cells analyzed by western blot. Constructs were transfected 48 hours prior to lysis. Cells were treated with 100 μM monensin 1 hour before lysing. (**C**) Quantification of B) Bars show mean; n=3 biological replicates. P-values are shown above connecting lines. (**D**) Western blot of ATG13/V_1_H DKO HEK293 cells transfected with WT, Y36A, Y36A/Δ176-191 V_1_H-FLAG constructs under mock and CASM-induced conditions (100 μM monensin). (**E**) Quantification of D) Bars show mean ± SD; n=3 biological replicates. P-values are shown above connecting lines.

**Fig. S13.**
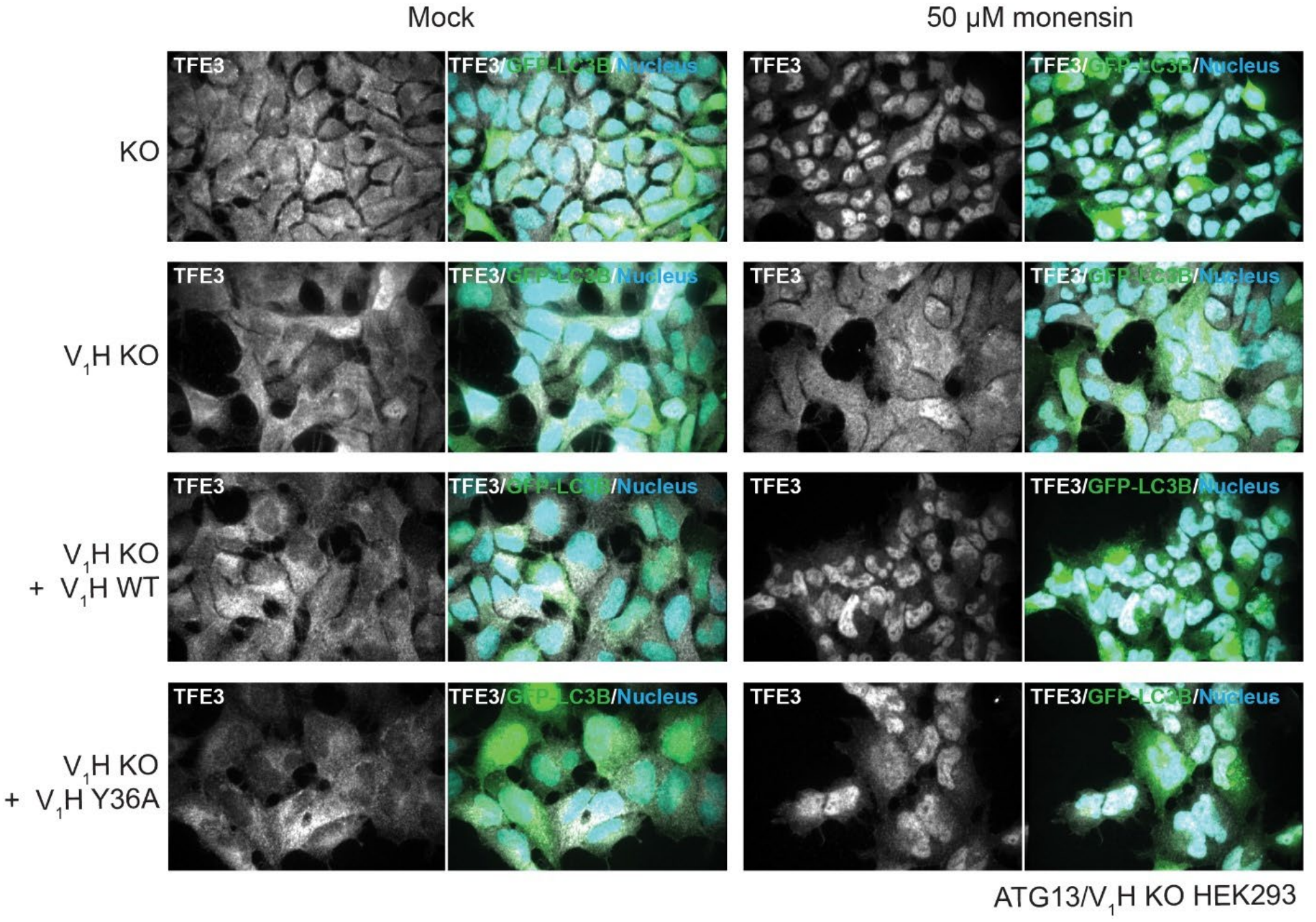
Representative images of TFE3 relocalisation from **Fig 2G**.

**Fig. S14.**
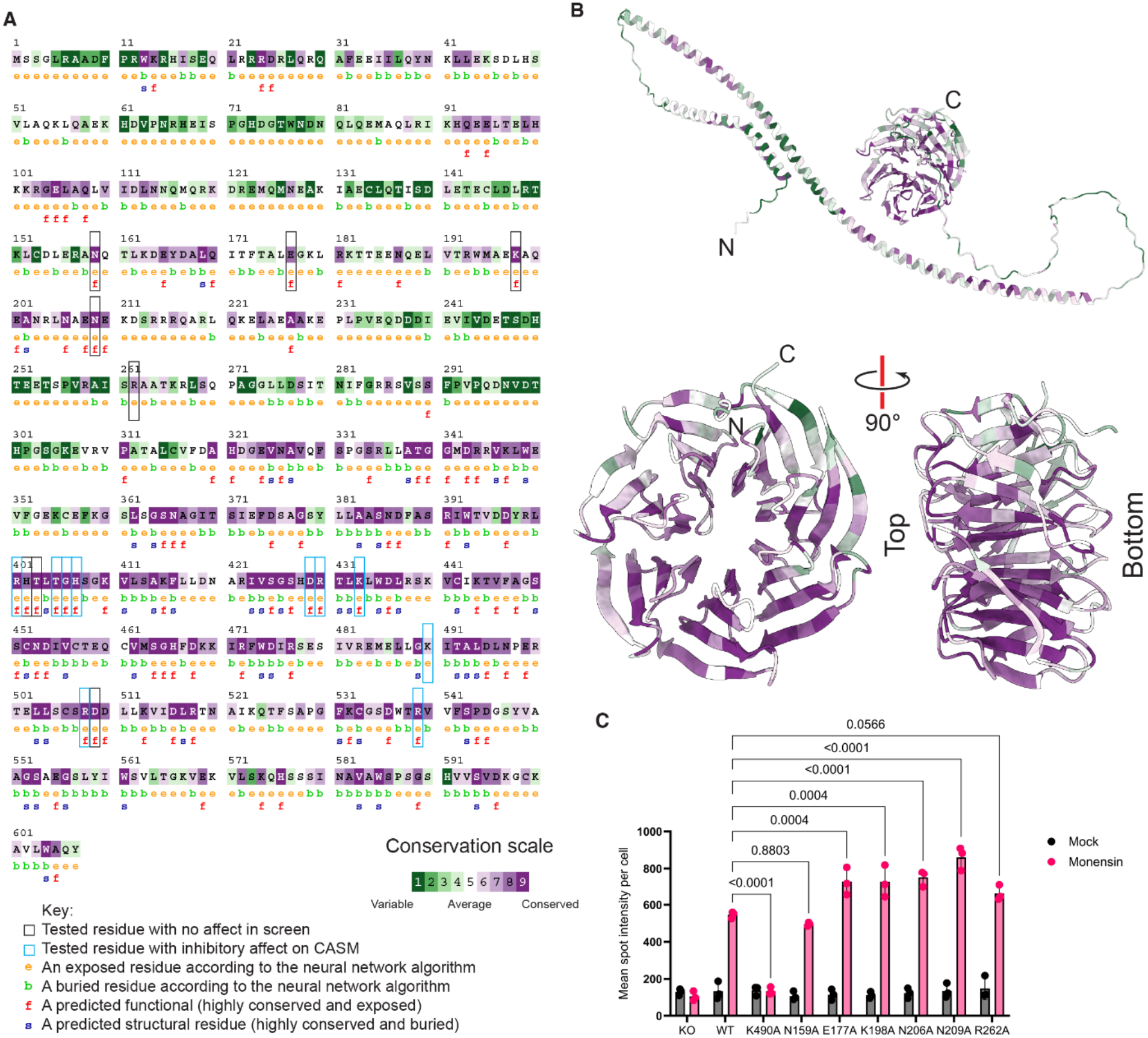
Conservation analysis and initial ATG16L1 mutant screen. (**A**) Conservation analysis of ATG16L1 using ConSurf. Residues that showed an effect are boxed in cyan, those with no effect are boxed in black. (**B**) Conservation mapped to a model of ATG16L1 generated by ConSurf. (**C**) Quantification of fig. S16A. Bars show mean ± SD; n=3 technical replicates. P-values are shown above connecting lines; two-way ANOVA with Tukey’s multiple comparisons.

**Fig. S15.**
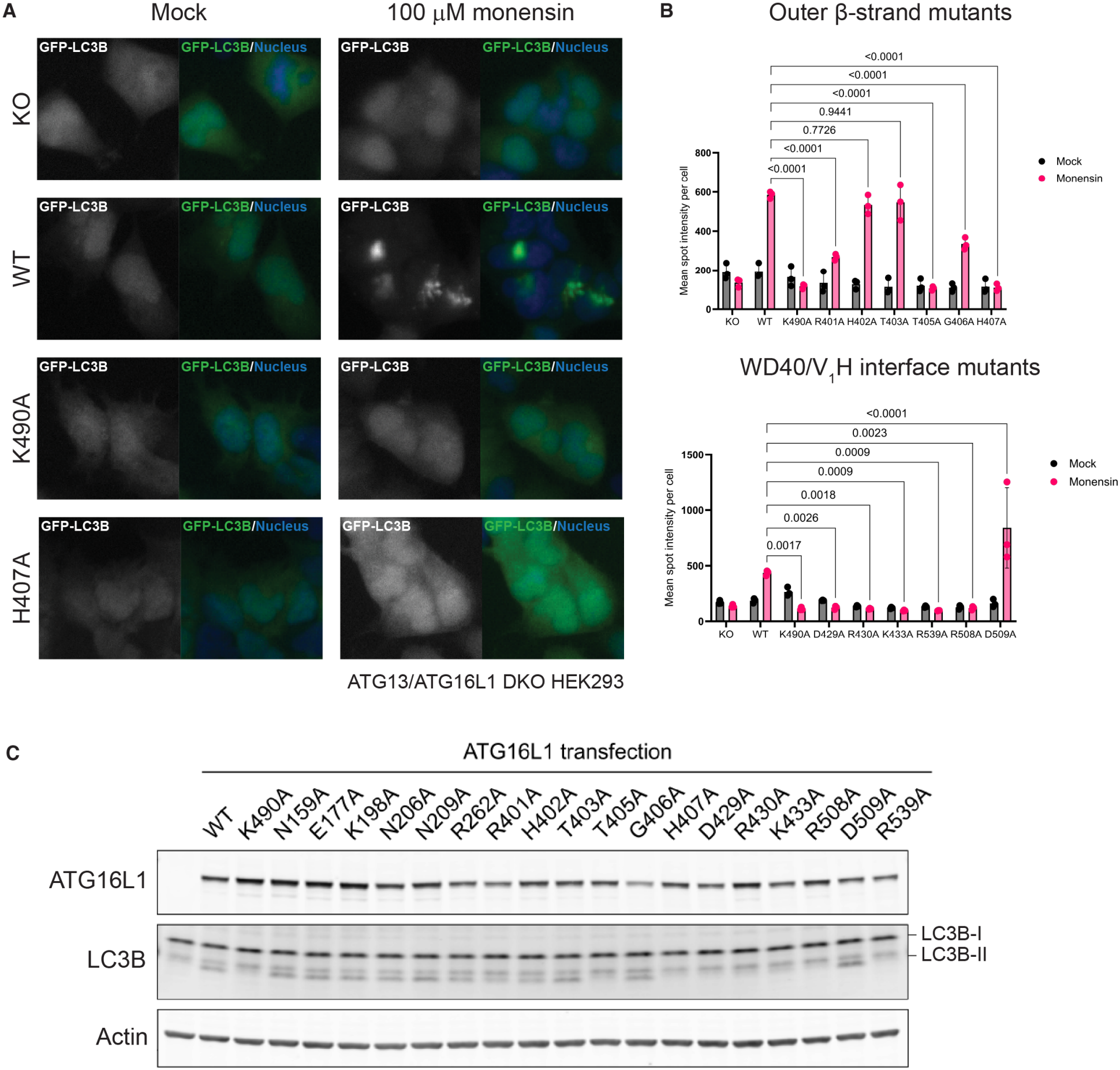
Validation of V_1_H and ATG16L1-WD40 domain interaction with ATG16L1 mutations. (**A**) Representative images of ATG13/ATG16L1 DKO HEK293 cells transfected with ATG16L1 constructs: KO, WT, K490A and H407A, under mock and CASM-induced 100 μM monensin conditions. (**B**) Quantification of A). Bars show mean ± SD; n=3 technical replicates. P-values are shown above connecting lines; two-way ANOVA with Tukey’s multiple comparisons. (**C**) Western blot analysis of ATG16L1 mutants transfected into ATG13/ATG16L1 DKO HEK293 cells.

**Fig. S16.**
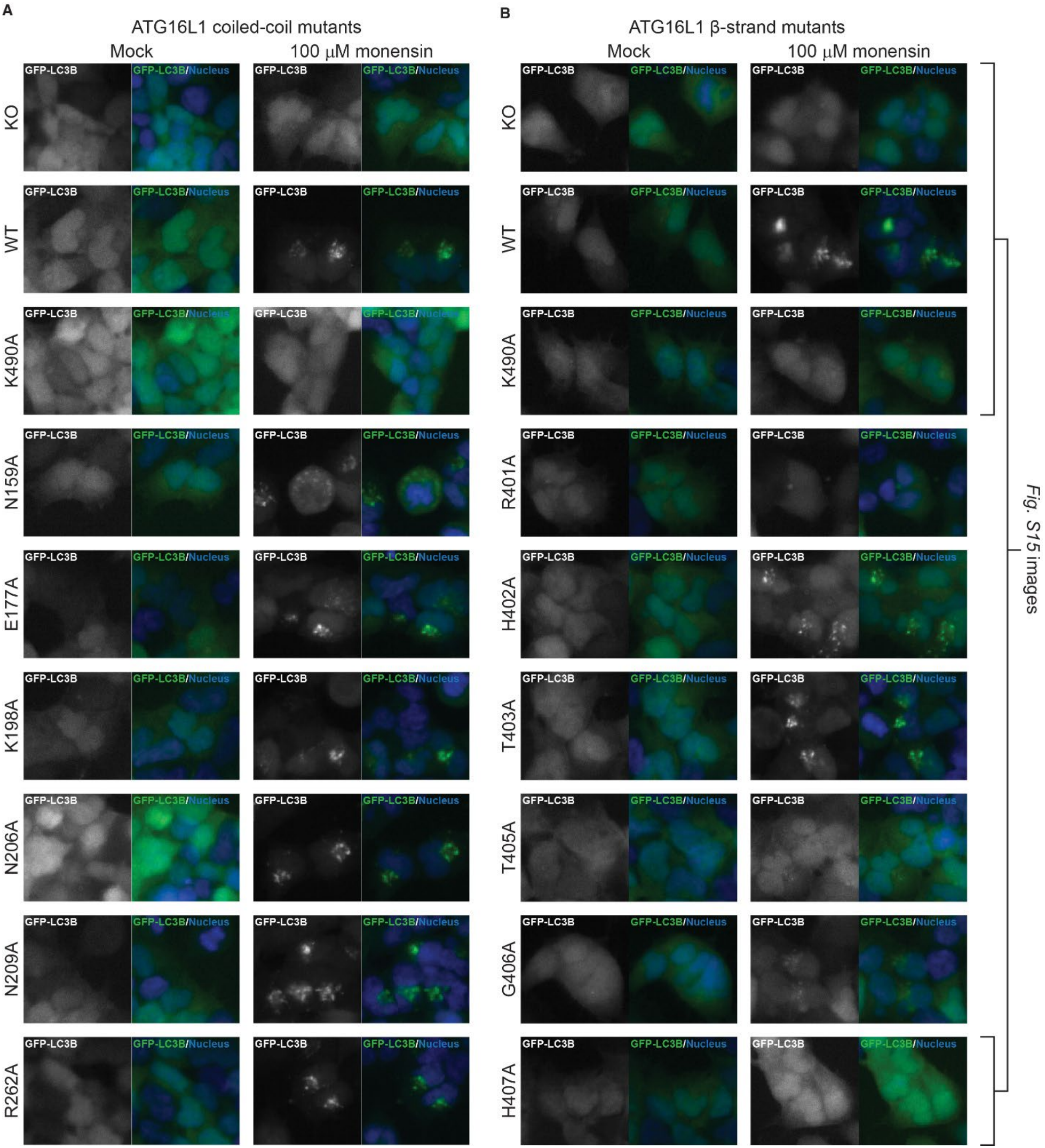
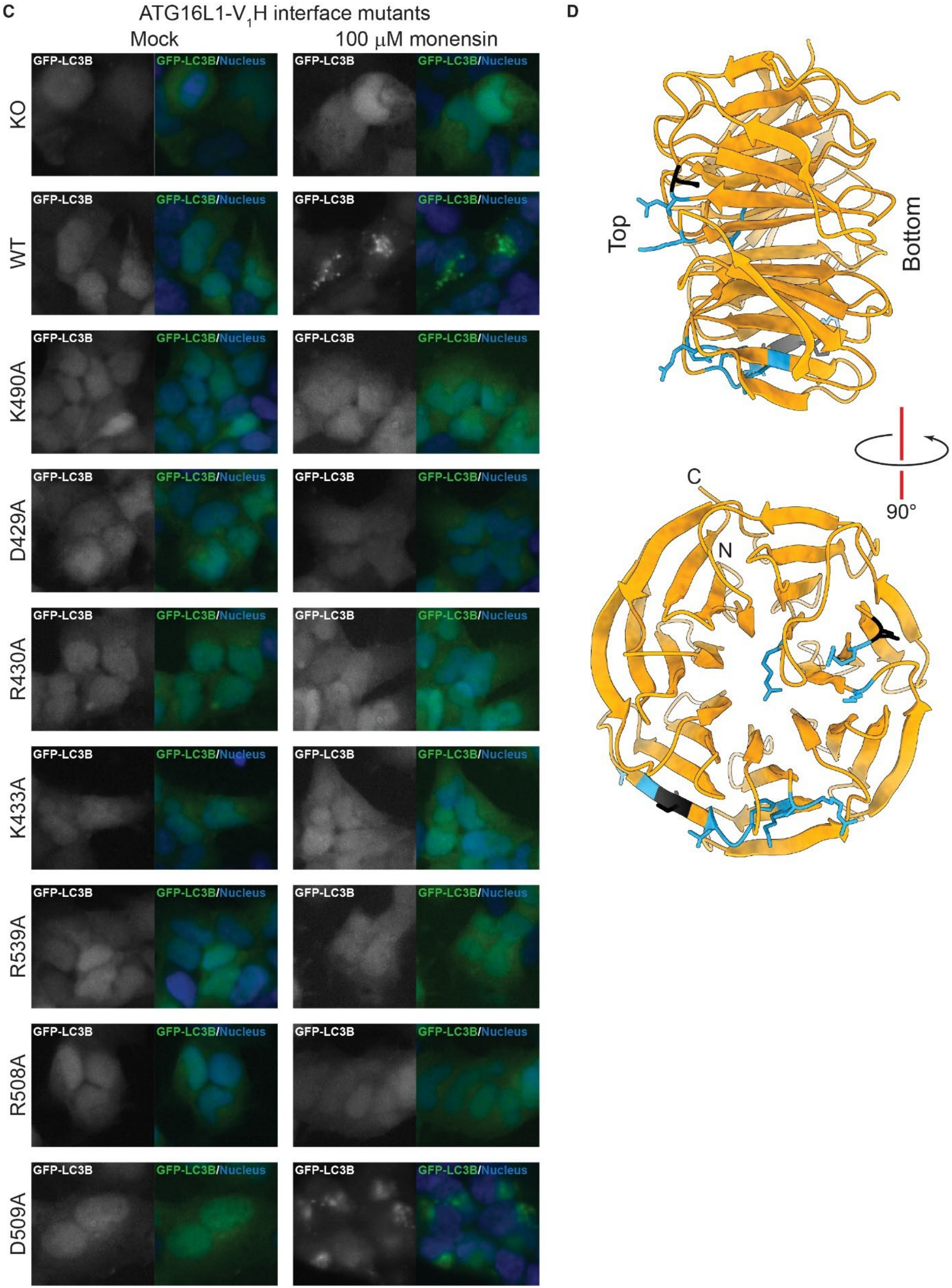
ATG16L1 mutant screen to identify residues essential for CASM. Representative images of ATG13/V_1_H DKO HEK293 cells transfected with ATG16L1 constructs designed to target (**A**) coiled-coil, (**B**) conserved outer β-strand and (**C**) V_1_H-ATG16L1 interface based on cryo-EM reconstruction in Fig. 2D and fig. S8A. (**D**) Tested mutants mapped to ATG16L1-WD40 domain model; all coiled-coil mutants did not inhibit CASM so are excluded. Blue residues inhibited CASM when mutated to alanine, while black residues did not inhibit CASM when mutated to alanine.

**Table S1.** Summary of V-ATPase rotational state, and mEAK-7 and ATG16L1-WD40 binding.

| **Protein species** | **Number of particles** | **Percentage of particles (%)** |
|---|---|---|
| State 1 | 46,655 | 29.1 |
| State 2 | 68,253 | 42.5 |
| State 3 | 45,578 | 28.4 |
| State 1 - WD40 bound | 6,948 | 4.3 |
| State 2 - WD40 bound no mEAK7 | 4,787 | 3.0 |
| State 2 – mEAK7 and WD40 bound | 4,356 | 2.7 |
| State 3 - WD40 bound | 5,404 | 3.4 |
| State 2 – no mEAK7 | 36,313 | 22.6 |
| State 2 – mEAK7 bound | 31,940 | 19.9 |
| Total mEAK7 bound | 31,940 | 19.9 |
| Total WD40 bound | 21,495 | 13.4 |
| Total | 160,486 | 100.0 |

**Table S2.** Cryo-EM data collection and refinement statistics for the consensus rotational state reconstructions. All resolutions are calculated from Fourier shell correlation (FSC) curves following gold standard refinement with correction for the effects of the mask for maps at FSC=0.143. Global map resolution is calculated from the consensus non-uniform (NU) refinement for each map. The sampling Compensation Factor (SCF) ^94,95^ conical FSC Area Ratio (cFAR) ^96^ were calculated from the consensus NU refinement map of each reconstruction.

|  | Consensus V-ATPase map | Rotational state 1 | Rotational state 2 | Rotational state 3 |
|---|---|---|---|---|
| **Data collection and processing** |  |  |  |  |
| Magnification | x130,000 | - | - | - |
| Voltage (kV) | 300 | - | - | - |
| Electron exposure (e<sup>–</sup>/Å<sup>2</sup>) | ~46 | - | - | - |
| Underfocus range (µm) | 2.0 to 0.5 | - | - | - |
| Pixel size (Å) | 0.955 | - | - | - |
| Symmetry imposed | C1 | - | - | - |
| Initial particle images (no.) | 1,714,684 | - | - | - |
| **Cryo-EM maps** |  |  |  |  |
| EMDB ID Composite Map | - | EMD-59715 | EMD-59744 | EMD-59758 |
| EMDB ID Consensus Map | - | EMD-59709 | EMD-59743 | EMD-59755 |
| EMDB IDs local refinements PS/V<sub>1</sub>/V<sub>o</sub>/V<sub>o</sub>a-e-f | - | EMD-59710/EMD-59711/EMD-59712/EMD-59713 | EMD-59739/EMD-59740/EMD-59741/EMD-59742 | EMD-59751/EMD-59752/EMD-59753/EMD-59754 |
| Final particle images (no.) | 160,486 | 46,655 | 68,253 | 45,578 |
| Global resolution (FSC=0.143, Å) | 3.2 | 3.1 | 3.1 | 3.2 |
| Composite component resolutions (FSC=0.143, Å) V<sub>1</sub>/V<sub>o</sub>/PS/V<sub>o</sub>a-e-f |  | 3.1/3.0/4.3/4.0 | 3.0/2.9/4.1/3.3 | 3.1/3.0/4.2/3.5 |
| Sharpening B-factor V<sub>1</sub>/V<sub>o</sub>/PS/V<sub>o</sub>a-e-f |  | -58.5/-54.8/-68.1/-94.6 | -64.6/-60.0/-72.4/-84.7 | -58.6/-54.2/-80.2/-73.1 |
| cFAR | 0.75 | 0.78 | 0.83 | 0.80 |
| SCF | - | 0.963 | 0.976 | 0.968 |
| **Model building** |  |  |  |  |
| PDB ID | - | 000034AN | - | 000034DT |
| Software | - | ISOLDE, ServalCat, Coot, Phenix | - | ISOLDE, ServalCat, Coot, Phenix |
| Protein residues | - | 9184 | - | 9223 |
| CaBLAM (%) | - | 3.24 | - | 4.16 |
| Model to map fit – CC(mask) | - | 0.93 | - | 0.93 |
| Ligand | - | 1 ADP | - | 1 ADP |
| RMSD bond length (Å) | - | 0.015 | - | 0.014 |
| RMSD bond angle (°) | - | 2.703 | - | 2.673 |
| Ramachandran outliers (%) | - | 2.02 | - | 2.48 |
| Ramachandran favoured (%) | - | 88.84 | - | 86.87 |
| Rotamer outliers (%) | - | 7.93 | - | 9.6 |
| Clashscore | - | 12.62 | - | 17.04 |
| Molprobity score | - | 2.88 | - | 3.1 |

**Table S3.** Cryo-EM data refinement statistics for the ATG16L1-WD40-bound rotational state reconstructions. All resolutions are calculated from Fourier shell correlation (FSC) curves following gold standard refinement with correction for the effects of the mask for maps at FSC=0.143. Global map resolution is calculated from the consensus non-uniform (NU) refinement for each map. The sampling Compensation Factor (SCF) conical FSC Area Ratio (cFAR) were calculated from the consensus NU refinement map of each reconstruction.

|  | ATG16L1-WD40-bound rotational state 1 V-ATPase | ATG16L1-WD40-bound rotational state 2 V-ATPase | ATG16L1-WD40-bound rotational state 3 V-ATPase |
|---|---|---|---|
| **Cryo-EM maps** |  |  |  |
| EMDB ID Composite Map | EMD-59729 | EMD-59782 | EMD-59790 |
| EMDB ID Consensus Map | EMD-59728 | EMD-59781 | EMD-59789 |
| EMDB IDs local refinements PS/V<sub>1</sub>/V<sub>1</sub>H+WD40/V<sub>o</sub>/V<sub>o</sub>a-e-f | EMD-59722/EMD-59723/EMD-59724/EMD-59725/EMD-59726 | EMD-59776/EMD-59777/EMD-59778/EMD-59779/EMD-59780 | EMD-59784/EMD-59785/EMD-59786/EMD-59787/EMD-59788 |
| Final particle images (no.) | 6,948 | 9,143 | 5,404 |
| Global resolution (FSC=0.143, Å) | 3.9 | 3.8 | 4.0 |
| Composite component resolutions (FSC=0.143, Å) V<sub>1</sub>/V<sub>o</sub>/PS/V<sub>o</sub>a-e-f/V<sub>1</sub>H+WD40 | 3.7/4.4/7.1/7.7/8.0 | 3.6/3.6/6.6/7.0/7.8 | 3.7/4.1/7.0/6.9/8.2 |
| Sharpening B-factor | 0/0/0/0/0 | 0/0/0/0/0 | 0/0/0/0/0 |
| cFAR | 0.69 | 0.72 | 0.71 |
| SCF | 0.970 | 0.974 | 0.969 |
| **Model building** |  |  |  |
| PDB ID | 000034AX | - | 000034EU |
| Software | ISOLDE, Coot, Phenix | - | ISOLDE, Coot, Phenix |
| Protein residues | 9485 | - | 9524 |
| CaBLAM (%) | 2.27 | - | 3.32 |
| Model to map fit – CC(mask) | 0.73 | - | 0.74 |
| Ligand | 1 ADP | - | 1 ADP |
| RMSD bond length (Å) | 0.012 | - | 0.012 |
| RMSD bond angle (°) | 2.186 | - | 2.236 |
| Ramachandran outliers (%) | 0.69 | - | 0.97 |
| Ramachandran favoured (%) | 93.54 | - | 91.76 |
| Rotamer outliers (%) | 4.68 | - | 5.06 |
| Clashscore | 6.27 | - | 8.22 |
| Molprobity score | 2.28 | - | 2.48 |

**Table S4.** Cryo-EM data refinement statistics for the consensus rotational state V_1_H proximal and distal conformation reconstructions. All resolutions are calculated from Fourier shell correlation (FSC) curves following gold standard refinement with correction for the effects of the mask for maps at FSC=0.143. Global map resolution is calculated from the consensus non-uniform (NU) refinement for each map. The sampling Compensation Factor (SCF) conical FSC Area Ratio (cFAR) were calculated from the consensus NU refinement map of each reconstruction.

|  | Rotational state 1 V-ATPase V<sub>1</sub>H proximal conformation | Rotational state 1 V-ATPase V<sub>1</sub>H distal conformation | Rotational state 2 V-ATPase V<sub>1</sub>H proximal conformation | Rotational state 2 V-ATPase V<sub>1</sub>H distal conformation | Rotational state 3 V-ATPase V<sub>1</sub>H proximal conformation | Rotational state 3 V-ATPase V<sub>1</sub>H distal conformation |
|---|---|---|---|---|---|---|
| **Cryo-EM maps** |  |  |  |  |  |  |
| EMDB ID Composite Map | EMD-59889 | EMD-59896 | EMD-59902 | EMD-59908 | EMD-59914 | EMD-59921 |
| EMDB ID Consensus Map | EMD-59888 | EMD-59895 | EMD-59901 | EMD-59907 | EMD-59913 | EMD-59920 |
| EMDB IDs local refinements PS/V<sub>1</sub>/V<sub>o</sub>/V<sub>o</sub>a-e-f | EMD-59884/EMD-59885/EMD-59886/EMD-59887 | EMD-59890/EMD-59891/EMD-59893/EMD-59894 | EMD-59897/EMD-59898/EMD-59899/EMD-59900 | EMD-59903/EMD-59904/EMD-59905/EMD-59906 | EMD-59909/EMD-59910/EMD-59911/EMD-59912 | EMD-59915/EMD-59916/EMD-59917/EMD-59918 |
| Final particle images (no.) | 24,441 | 22,214 | 36,319 | 31,934 | 26,261 | 19,317 |
| Global resolution (FSC=0.143, Å) | 3.3 | 3.3 | 3.4 | 3.4 | 3.3 | 3.4 |
| Composite component resolutions (FSC=0.143, Å) V<sub>1</sub>/V<sub>o</sub>/PS/V<sub>o</sub>a-e-f | 3.2/3.2/4.6/6.5 | 3.2/3.2/4.7/4.6 | 3.2/3.1/4.3/3.9 | 3.2/3.1/4.5/4.0 | 3.2/3.1/4.3/3.8 | 3.3/3.3/6.0/5.6 |
| Sharpening B-factor V<sub>1</sub>/V<sub>o</sub>/PS/V<sub>o</sub>a-e-f | -49.7/-44.8/-86.5/-142.8 | -45.9/-43.0/-111.8/-117.6 | -57.2/-53.5/-79.9/-68.4 | -52.6/-50.0/-104.8/-79.2 | -50.0/-46.7/-82.9/-75.9 | -42.4/-39.5/-320.3/-277.9 |
| cFAR | 0.77 | 0.77 | 0.80 | 0.80 | 0.78 | 0.73 |
| SCF | 0.965 | 0.961 | 0.975 | 0.976 | 0.969 | 0.968 |

**Table S5.** Cryo-EM data refinement statistics for the ATG16L1-WD40-bound rotational state V_1_H proximal and distal conformation reconstructions. All resolutions are calculated from Fourier shell correlation (FSC) curves following gold standard refinement with correction for the effects of the mask for maps at FSC=0.143. Global map resolution is calculated from the consensus non-uniform (NU) refinement for each map. The sampling Compensation Factor (SCF) conical FSC Area Ratio (cFAR) were calculated from the consensus NU refinement map of each reconstruction.

|  | ATG16L1-WD40-bound rotational state 1 V-ATPase V<sub>1</sub>H proximal conformation | ATG16L1-WD40-bound rotational state 1 V-ATPase V<sub>1</sub>H distal conformation | ATG16L1-WD40-bound rotational state 2 V-ATPase V<sub>1</sub>H proximal conformation | ATG16L1-WD40-bound rotational state 2 V-ATPase V<sub>1</sub>H distal conformation | ATG16L1-WD40-bound rotational state 3 V-ATPase V<sub>1</sub>H proximal conformation | ATG16L1-WD40-bound rotational state 3 V-ATPase V<sub>1</sub>H distal conformation |
|---|---|---|---|---|---|---|
| **Cryo-EM maps** |  |  |  |  |  |  |
| EMDB ID Composite Map | EMD-59928 | EMD-59935 | EMD-59942 | EMD-59951 | EMD-59959 | EMD-59966 |
| EMDB ID Consensus Map | EMD-59927 | EMD-59934 | EMD-59941 | EMD-59950 | EMD-59958 | EMD-59965 |
| EMDB IDs local refinements PS/V<sub>1</sub>/V<sub>1</sub>H+WD40/V<sub>o</sub>/V<sub>o</sub>a-e-f | EMD-59922/EMD-59923/EMD-59924/EMD-59925/EMD-59926 | EMD-59929/EMD-59930/EMD-59931/EMD-59932/EMD-59933 | EMD-59936/EMD-59937/EMD-59938/EMD-59939/EMD-59940 | EMD-59945/EMD-59946/EMD-59947/EMD-59948/EMD-59949 | EMD-59952/EMD-59953/EMD-59955/EMD-59956/EMD-59957 | EMD-59960/EMD-59961/EMD-59962/EMD-59963/EMD-59964 |
| Final particle images (no.) | 3,610 | 3,338 | 4,741 | 4,402 | 2,628 | 2,776 |
| Global resolution (FSC=0.143, Å) | 4.5 | 4.5 | 4.2 | 4.3 | 4.5 | 4.5 |
| Composite component resolutions (FSC=0.143, Å) V<sub>1</sub>/V<sub>o</sub>/ PS/V<sub>o</sub>a-e-f/V<sub>1</sub>H+WD40 | 4.0/6.8/7.5/9.4/8.5 | 4.0/7.9/7.6/8.9/9.2 | 3.9/4.3/7.0/7.4/8.3 | 4.0/4.4/7.5/8.0/8.5 | 4.1/6.4/7.5/9.0/9.1 | 4.2/6.7/7.7/8.4/9.5 |
| Sharpening B-factor V<sub>1</sub>/V<sub>o</sub>/ PS/V<sub>1</sub>H+WD40 | 0/0/0/0/0 | 0/0/0/0/0 | 0/0/0/0/0 | 0/0/0/0/0 | 0/0/0/0/0 | 0/0/0/0/0 |
| cFAR | 0.58 | 0.57 | 0.72 | 0.64 | 0.54 | 0.62 |
| SCF | 0.971 | 0.963 | 0.972 | 0.973 | 0.962 | 0.968 |

**Table S6.**
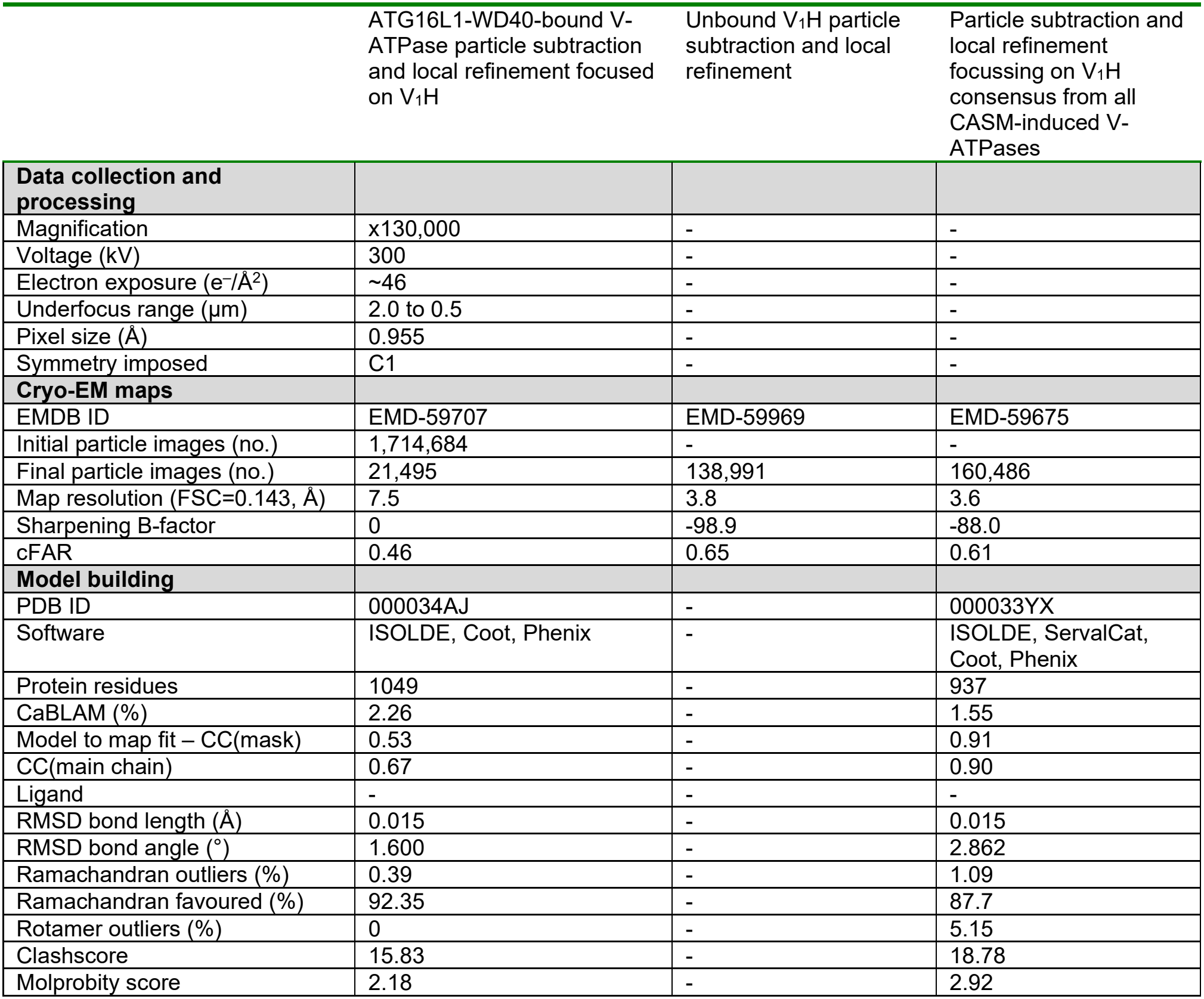
Cryo-EM data collection and refinement statistics for the ATG16L1-WD40-bound V-ATPase particle subtraction and local refinement of ATG16L1-WD40 domain, V_1_H, V_o_a1-NTD, V_1_E and V_1_G. All resolutions are calculated from Fourier shell correlation (FSC) curves following gold standard refinement with correction for the effects of the mask for maps at FSC=0.143. Global map resolution is calculated from the consensus non-uniform (NU) refinement for each map. The conical FSC Area Ratio (cFAR) was calculated from the local refinement map of each reconstruction.

|  | ATG16L1-WD40-bound V-ATPase particle subtraction and local refinement focused on V<sub>1</sub>H | Unbound V<sub>1</sub>H particle subtraction and local refinement | Particle subtraction and local refinement focussing on V<sub>1</sub>H consensus from all CASM-induced V-ATPases |
|---|---|---|---|
| **Data collection and processing** |  |  |  |
| Magnification | x130,000 | - | - |
| Voltage (kV) | 300 | - | - |
| Electron exposure (e<sup>–</sup>/Å<sup>2</sup>) | ~46 | - | - |
| Underfocus range (µm) | 2.0 to 0.5 | - | - |
| Pixel size (Å) | 0.955 | - | - |
| Symmetry imposed | C1 | - | - |
| **Cryo-EM maps** |  |  |  |
| EMDB ID | EMD-59707 | EMD-59969 | EMD-59675 |
| Initial particle images (no.) | 1,714,684 | - | - |
| Final particle images (no.) | 21,495 | 138,991 | 160,486 |
| Map resolution (FSC=0.143, Å) | 7.5 | 3.8 | 3.6 |
| Sharpening B-factor | 0 | -98.9 | -88.0 |
| cFAR | 0.46 | 0.65 | 0.61 |
| **Model building** |  |  |  |
| PDB ID | 000034AJ | - | 000033YX |
| Software | ISOLDE, Coot, Phenix | - | ISOLDE, ServalCat, Coot, Phenix |
| Protein residues | 1049 | - | 937 |
| CaBLAM (%) | 2.26 | - | 1.55 |
| Model to map fit – CC(mask) | 0.53 | - | 0.91 |
| CC(main chain) | 0.67 | - | 0.90 |
| Ligand | - | - | - |
| RMSD bond length (Å) | 0.015 | - | 0.015 |
| RMSD bond angle (°) | 1.600 | - | 2.862 |
| Ramachandran outliers (%) | 0.39 | - | 1.09 |
| Ramachandran favoured (%) | 92.35 | - | 87.7 |
| Rotamer outliers (%) | 0 | - | 5.15 |
| Clashscore | 15.83 | - | 18.78 |
| Molprobity score | 2.18 | - | 2.92 |

**Table S7.** Cryo-EM data refinement statistics for the V-ATPase with and without the ATG16L1-WD40 domain and mEAK-7. All resolutions are calculated from Fourier shell correlation (FSC) curves following gold standard refinement with correction for the effects of the mask for maps at FSC=0.143. Global map resolution is calculated from the consensus non-uniform (NU) refinement for each map. The sampling Compensation Factor (SCF) conical FSC Area Ratio (cFAR) were calculated from the consensus NU refinement map of each reconstruction.

|  | Rotational state 2 V-ATPase | Rotational state 2 V-ATPase mEAK-7-bound | Rotational state 2 V-ATPase WD40-bound | Rotational state 2 V-ATPase mEAK-7-bound and WD40-bound |
|---|---|---|---|---|
| **Cryo-EM maps** |  |  |  |  |
| EMDB ID Composite Map | EMD-59769 | EMD-59775 | EMD-59797 | EMD-59805 |
| EMDB ID Consensus Map | EMD-59768 | EMD-59774 | EMD-59796 | EMD-59804 |
| EMDB IDs local refinements PS/V<sub>1</sub>/V<sub>o</sub>/V<sub>o</sub>a-e-f/V<sub>1</sub>H+WD40 | EMD-59763/EMD-59765/EMD-59766/EMD-59767 | EMD-59770/EMD-59771/EMD-59772/EMD-59773 | EMD-59791/EMD-59792/EMD-59794/EMD-59795/ EMD-59793 | EMD-59798/EMD-59799/EMD-59801/EMD-59803/EMD-59800 |
| Final particle images (no.) | 36,313 | 31,940 | 4,787 | 4,356 |
| Global resolution (FSC=0.143, Å) | 3.3 | 3.4 | 4.1 | 4.3 |
| Composite component resolutions (FSC=0.143, Å)<br>V<sub>1</sub>/V<sub>o</sub>/ PS/V<sub>o</sub>a-e-f/V<sub>1</sub>H+WD40 | 3.1/3.1/4.4/3.8 | 3.2/3.1/4.4/3.9 | 3.8/4.2/7.2/7.6/7.8 | 3.9/4.3/7.0/8.1/8.6 |
| Sharpening B-factor | -50.4/-52.1/-83.1/-83.1 | -49.1/-49.8/-86.9/-70.1 | 0/0/0/0/0 | 0/0/0/0/0 |
| cFAR | 0.82 | 0.83 | 0.66 | 0.71 |
| SCF | 0.974 | 0.976 | 0.973 | 0.969 |
| **Model building** |  |  |  |  |
| PDB ID | 000034EI | 000034EQ | 000034EV | 000034EX |
| Software | ISOLDE, ServalCat, Coot, Phenix | ISOLDE, ServalCat, Coot, Phenix | ISOLDE, Coot, Phenix | ISOLDE, Coot, Phenix |
| Protein residues | 9223 | 9633 | 9524 | 9934 |
| CaBLAM (%) | 3.83 | 4.53 | 3.12 | 3.45 |
| Model to map fit – CC(mask) | 0.91 | 0.90 | 0.76 | 0.74 |
| Ligand | 1 ADP | 1 ADP | 1 ADP | 1 ADP |
| RMSD bond length (Å) | 0.014 | 0.015 | 0.011 | 0.011 |
| RMSD bond angle (°) | 2.574 | 2.635 | 2.151 | 2.110 |
| Ramachandran outliers (%) | 2.07 | 3.06 | 0.79 | 0.91 |
| Ramachandran favoured (%) | 88.52 | 86.56 | 92.02 | 91.72 |
| Rotamer outliers (%) | 9.62 | 8.95 | 5.39 | 4.51 |
| Clashscore | 15.16 | 17.85 | 7.08 | 7.56 |
| Molprobity score | 3.02 | 3.1 | 2.43 | 2.41 |

## Notes

### Competing Interest Statement

The authors have declared no competing interest.

